# Multiresolution spatial transcriptomics reveals niche-specific interferon responses to plaque-directed TREM2 modulation

**DOI:** 10.64898/2026.12.23.776424

**Authors:** Benedek Pesti, Roberta Lauria, Nadine Kumpesa, Solveig Badillo, Sabrina Kehm, Nicolas Giroud, Marion Richardson, Annie Girardeau, Verena Doblmayr, Livia Takacs, Christophe Schweitzer, Eva Mracsko, Jens Niewoehner, Sven Rottenberg, Marc Sultan, Alma Andersson, Markus Britschgi, Kerstin Hahn, Alberto Valdeolivas

## Abstract

Clinical trials of TREM2-targeting antibodies in Alzheimer’s disease have faced setbacks due to lack of efficacy or safety concerns. Here, we investigate an Fc-silenced TREM2/Aβ bispecific antibody designed to preferentially engage plaque-associated microglia. It enabled Aβ-coated beads uptake and activated the TREM2 signaling pathway in cell culture. While acute in vivo dosing enhanced amyloid uptake, chronic administration yielded a region-specific reduction in thalamic plaque burden without altering cortical or hippocampal load. Combining multiresolution spatial transcriptomics with immunostaining for amyloid plaques, we uncover that TREM2/Aβ antibody-mediated modulation triggers an acute, spatially restricted interferon-stimulated program within microglia-enriched plaque niches. This localized neuroimmune response features interacting interferon-responsive microglia, astrocytes, and oligodendrocytes within focal microenvironments containing sparse T cells. These findings reveal a spatially concentrated immune axis driven by TREM2 modulation on plaque-associated microglia, emphasizing the necessity of resolving local cellular states when evaluating microglia-targeted therapies.

## Main

Alzheimer’s disease (AD) is characterized in the brain by the accumulation of amyloid-β (Aβ) plaques and tau pathology, accompanied by synaptic loss and neurodegeneration.^1^ Aβ plaque deposition precedes clinical symptoms and remains a key target for early intervention. Responses to these plaques are shaped by microglia, which are linked to genetic disease risk.^2^

In aging and disease, microglia adopt context-dependent transcriptional states, including disease-associated microglia (DAM) and interferon-responsive microglia (IRM).^3–5^ Based on experimental models, microglia clear apoptotic cells and myelin debris,^6–8^ and can promote plaque phagocytosis and protect adjacent neurons from Aβ-mediated toxicity by forming a microglial barrier.^3,9^ Microglia can also drive neurodegeneration through sustained inflammatory cytokine release and complement-mediated aberrant pruning of functional synapses.^10–12^ In such inflammatory contexts, IRMs occur alongside interferon-responsive astrocytes (IRA), oligodendrocytes (IRO) and infiltrating T cells.^11,13,14^ The spatial organization of such cellular responses can be investigated using spatial transcriptomics.^15–17^ Recent spatial analyses identified amyloid plaque-adjacent microglial interferon responses and CD8⁺ T cell hubs associated with CXCL10 signaling in mice.^18^ Yet, the functional consequences and pharmacological modulation of these microglial states remain incompletely understood.

A key regulator of plaque-associated microglial state transitions is triggering receptor expressed on myeloid cells 2 (TREM2).^3^ The loss-of-function (LoF) mutation R47H in TREM2 is associated with AD risk and progression,^19–22^ and has been linked to impaired microglial activation, metabolism, survival and phagocytic responses.^23,24^ In the brain, TREM2 is expressed predominantly by microglia and is proposed to function as a sensor for diverse ligands, including Aβ oligomers, Apolipoprotein E (ApoE), and anionic lipids; this function is impaired in LoF variants.^25–29^

Given its key role in regulating microglial state and function, TREM2 has emerged as a prominent therapeutic target.^30–36^ TREM2-targeting antibodies and small molecules act through distinct mechanisms and can elicit different responses in microglia and other TREM2-expressing myeloid cells.^31,37–39^ A critical challenge for current stalk-region targeting TREM2 antibodies is their broad activity across TREM2-expressing cells in both the periphery and the brain, leading to safety findings that halted their clinical development.^31^ These limitations motivate targeted approaches to safely modulate microglia specifically near plaques. However, it remains unclear how plaque-directed TREM2 engagement shapes microglial transcriptional responses and whether these differ across plaque niches or brain regions.

Here, we investigate an Fc-silenced TREM2/Aβ bispecific antibody designed to preferentially engage plaque-associated microglia. The antibody showed functional activity in vitro and in an acute in vivo amyloid-uptake assay, whereas chronic treatment reduced plaque burden in a region-specific manner. Using spatial transcriptomics, we found that acute treatment induced an interferon-associated program enhanced in microglia-enriched plaque niches associated with focal glial–immune hubs. Together, these findings highlight how local tissue context shapes responses to TREM2-directed modulation.

## Results

### A TREM2/Aβ bispecific antibody promotes Aβ uptake and TREM2–DAP12 signaling in vitro

To selectively modulate plaque-associated microglia in a targeted manner, we engineered Fc-effector-silenced TREM2/Aβ bispecific antibodies (Fig. 1a; Supplementary Table 1; Methods).^40^ Fc-silencing was chosen to avoid cross-linking TREM2 with Fcɣ receptors which could lead to aberrant myeloid cell activation, and development of amyloid-related imaging abnormalities, as observed for a Fc-competent TREM2 antibody tested in clinical trials.^41^ The Aβ binder was a variant of gantenerumab because of its selectivity to fibrillar Aβ and amyloid plaques.^42^ Typical bivalent, agonistic TREM2 antibodies bind to the stalk region and induce the canonical signaling pathway by clustering TREM2 on the cell surface.^31,35,36,43,44^ The selected TREM2 binder targets the extracellular Ig V-like domain, enabling greater sterical freedom. We hypothesized that decoration of amyloid plaques with a TREM2/Aβ bispecific antibody will lead to the required clustering of TREM2 on microglia associated with amyloid plaques. In a 1+1 format, a TREM2/Aβ bispecific antibody promoted dose-dependent uptake of Aβ_1-42_ peptide-coated, pHrodo-labeled beads by human THP-1 monocytic cells in the low nanomolar range (Fig. 1b). This activity required both binding specificities, as Fc-silent antibodies ‘ref TREM2 mAb’, ‘TREM2/DP47 bs mAb (1+1)’, and ‘DP47/Aβ bs mAb (1+1)’ lacking either TREM2 or Aβ binding did not promote bead uptake (Fig. 1b; Extended Data Fig. 1a). The reference antibody ‘ref TREM2/Aβ bs mAb (1+1)’ with an overlapping epitope as our TREM2/Aβ bispecific antibody, showed similar uptake activity. This confirms that the effect is reproducible between different TREM2/Aβ bispecific antibodies. The uptake can be slightly augmented in the 2+2 format as exemplified by ‘TREM2/Aβ bs mAb (2+2)’ yet it does not reach the picomolar potency of Fc-competent anti-Aβ antibodies (Fig. 1b; Extended Data Fig. 1a). This overall weak uptake activity in contrast to Fc-competent anti-Aβ antibodies suggests that phagocytosis is possible yet it remains unclear if it is relevant as mode of action of the tested TREM2/Aβ bispecific antibodies.

**Figure 1.**
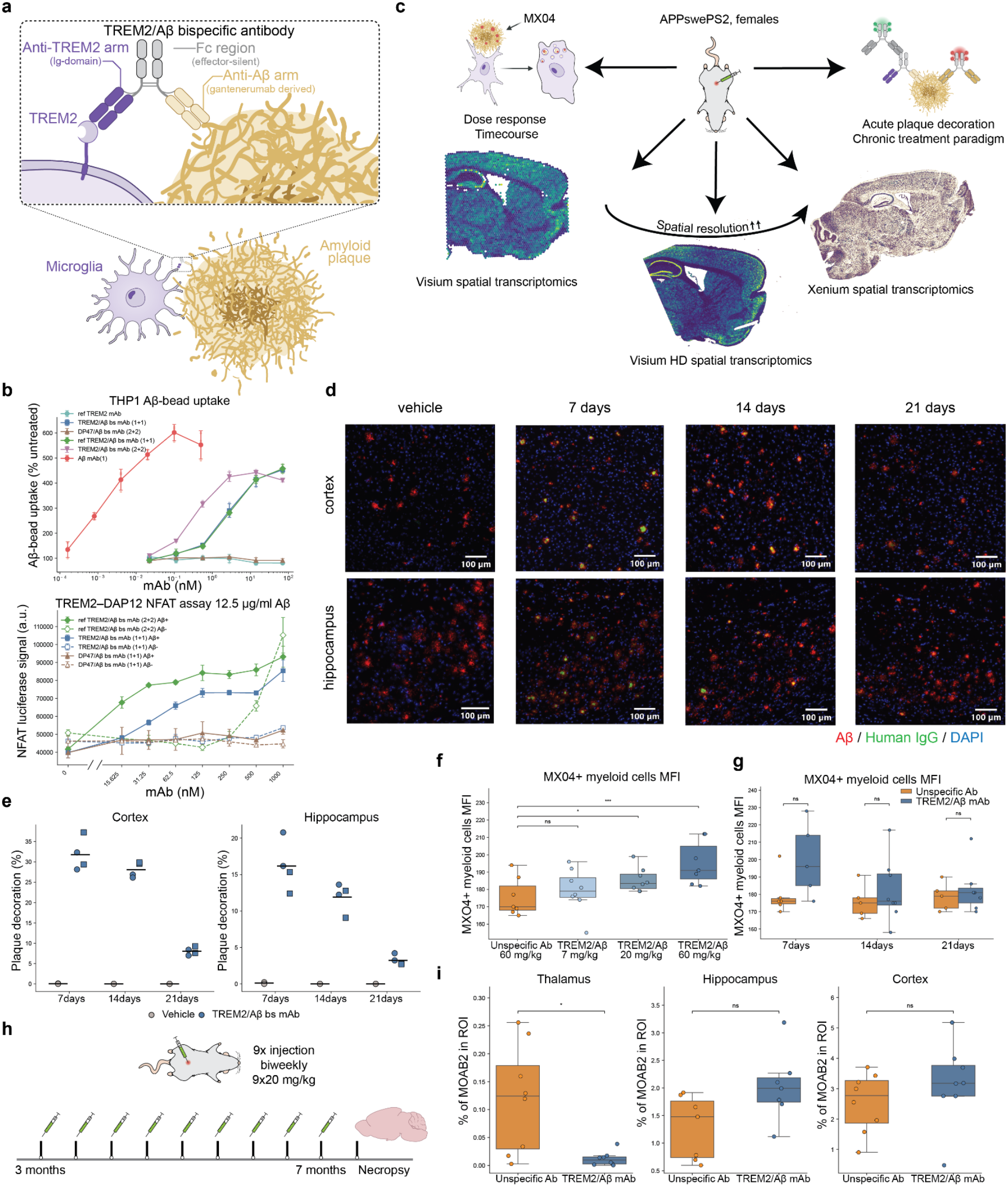
TREM2/Aβ bispecific antibody engages amyloid plaques and promotes microglial-mediated uptake of amyloid without robust effect on plaque clearance. **(a)** Schematic of the Fc-silent TREM2/Aβ bispecific antibody targeting aggregated Aβ and TREM2 on microglia in the vicinity of amyloid plaques. **(b)** Top, THP-1 uptake of Aβ_1-42_ peptide-coated pHrodo beads, normalized to untreated cells, following incubation with TREM2/Aβ or control antibodies. Points denote technical replicates; symbols show mean ± s.d. Bottom, TREM2–DAP12 NFAT luciferase reporter activity with or without 12.5 µg/ml immobilized Aβ_1-42_ peptide. Data are mean ± s.d. from three technical replicates. **(c)** In vivo study design in female APPswePS2 mice. **(d)** Representative immunofluorescence showing antibody (60 mg/kg) localization to amyloid plaques at 7, 14 and 21 days after injection in cortex and hippocampus. Scale bars, 100 µm. **(e)** Antibody-positive plaque area (%) in cortex and hippocampus at 7, 14 and 21 d after injection of TREM2/Aβ bispecific mAb or vehicle. TREM2/Aβ bispecific mAb, *n* = 2 mice per time point; vehicle, *n* = 1; two sections per mouse. Symbols denote individual sections (a distinct symbol per mouse) and horizontal lines the mean of the mouse-level averages. **(f)** MX04⁺ myeloid-cell mean fluorescence intensity (MFI) across dose groups (control, *n* = 7; TREM2/Aβ bispecific antibody, 7/20/60 mg/kg, *n* = 8/8/7). Values are shown on the original scale; statistics used log₂-transformed MFI in a linear model with experimenter and experimental day as covariates, followed by Dunnett’s test versus control. \**P*adj < 0.05, \*\*\**P*adj < 0.001; ns, not significant. **(g)** MX04⁺ myeloid cells MFI at 7, 14 and 21 days after TREM2/Aβ bispecific mAb or unspecific antibody administration (60 mg/kg). Sample sizes were 6/5, 5/8 and 5/7 TREM2/Aβ bispecific mAb or control unspecific antibody groups, respectively. Groups were compared by two-sided Wilcoxon rank-sum tests with Holm correction; ns, not significant. **(h)** Schematic of chronic prophylactic treatment regimen. **(i)** Amyloid plaque burden in thalamus, hippocampus and cortex after 4 months of TREM2/Aβ bispecific antibody or unspecific antibody (20 mg/kg). *n* = 8 per group for thalamus and cortex and *n* = 7 for hippocampus. Groups were compared by two-sided Wilcoxon rank-sum tests with Holm adjustment. \**P*adj < 0.05; ns, not significant.

It is well established that activation of the TREM2 signaling pathway requires the formation and clustering of the heterodimer TREM2/DAP12 on the cell surface.^31,35,36,43,44^ To test how TREM2/Aβ bispecific antibodies trigger TREM2 receptors, we coated Aβ_1-42_ onto a culture plate surface and incubated TREM2–DAP12 NFAT Jurkat reporter cells in the presence of TREM2/Aβ bispecific antibodies. We induced weak-to-moderate, dose-dependent luciferase activation in the presence of 12.5 µg/ml (Fig. 1b) and 50 µg/ml Aβ_1-42_ (Extended Data Fig. 1b). Similar to the beads uptake assay, the combination of TREM2 and Aβ_1-42_ binding was required to activate the cellular function as demonstrated by the lack of signaling for DP47/Aβ bs mAb (1+1) or in the absence of Aβ_1-42_. Only at very high concentrations of ref TREM2/Aβ bs mAb (2+2) the reporter cell was activated and in the presence of Aβ_1-42_ this antibody was slightly superior to TREM2/Aβ bs mAb (1+1), indicating that some degree of clustering of TREM2 is required to induce the observed weak cellular activity.

Together, these experiments demonstrated that Fc-silent TREM2/Aβ bispecific antibodies can simultaneously engage an Aβ substrate and TREM2 on monocytes in vitro, which is sufficient to induce moderate phagocytosis.

### A TREM2/Aβ bispecific antibody engages amyloid plaques and promotes microglial phagocytosis in vivo

Certain monospecific, agonistic TREM2 antibodies are described to induce barrier formation of microglia around amyloid plaques and induce phagocytosis of Aβ.^35,36^ We next tested in APPswePS2 transgenic mice how the TREM2/Aβ antibody ‘TREM2/Aβ bs mAb (1+1)’ modulates microglia engagement at amyloid plaques (Fig. 1c). Although the 2+2 format showed slightly stronger in vitro potency, we chose the 1+1 format because it is pharmacologically a more optimal IgG format for in vivo application than the much larger 2+2 format. First, to assess the localization of the TREM2/Aβ bispecific antibody to amyloid plaques over time, mice received a single intraperitoneal 60 mg/kg bolus of TREM2/Aβ antibody or vehicle, followed by immunofluorescence (IF) analysis of the cortex and hippocampus. The TREM2/Aβ antibody successfully decorated amyloid plaques, with robust signal co-localization observed at 7, 14 and 21 days (Fig. 1d). Plaque decoration was highest at day 7 and subsequently declined over time (Fig. 1e). This established colocalization of the TREM2/Aβ antibody with plaques.

In a next step we tested how the TREM2/Aβ antibody acutely modulates the engagement of microglia with plaques. This was analyzed by detecting the amyloid uptake in isolated microglia by flow cytometry using the amyloid structure-binding fluorescent dye Methoxy-X04 (MX04; Extended Data Fig. 1c).^45^ Uptake triggered by this bispecific antibody was compared to non-targeting DP47 human IgG-PGLALA antibody (unspecific Ab). One week after a single bolus we observed dose-dependent increase of mean fluorescence intensity (MFI) in MX04+ cells, consistent with increased amyloid uptake per cell (Fig. 1f, Extended Data Fig. 1d). In a separate time-course experiment following dosing with 60 mg/kg TREM2/Aβ bispecific antibody, MX04 MFI was nominally increased at day 7 and returned toward baseline at days 14 and 21 (Fig. 1g). In both experiments, the proportion of MX04+ brain myeloid cells was less affected than MX04 MFI (Fig. 1f,g and Extended Data Fig. 1e), suggesting that the TREM2/Aβ antibody predominantly increased amyloid uptake per cell. Together, these findings suggest that a TREM2/Aβ antibody can modulate microglia to engage amyloid plaques in an acute setting.

Next we wanted to explore whether the acute uptake has any relevance in a chronic prevention dosing paradigm. The mice received biweekly injections of the TREM2/Aβ antibody (20 mg/kg) or unspecific, DP47 human IgG-PGLALA antibody over 4 months (Fig. 1h). Surprisingly, no clear TREM2/Aβ antibody-mediated effect was detected in the cortex or hippocampus whereas the TREM2/Aβ group revealed a very low plaque burden in the thalamus compared with controls (Fig. 1i). This lack of a robust chronic effect of the TREM2/Aβ antibody on microglia at amyloid plaques led us to the hypothesis that the TREM2 engagement may trigger a different cellular response than what is usually expected. We thus turned to spatial transcriptomics to investigate the transcriptional profiles of plaque-associated microglia.^46^

### Spatial profiling identifies phagocytic and interferon programs associated with amyloid plaques

We first established a baseline of gene-expression changes associated with plaque accumulation in APPswePS2 mice. Four coronal formalin-fixed and paraffin-embedded (FFPE) brain sections from 7-month-old females were profiled by Visium ST combined with Aβ plaque IF (Fig. 2a). After preprocessing, 7,303 Visium spots were retained for analysis (mean, 1,826 per section; Extended Data Fig. 2a). The resulting expression profiles delineated anatomical brain regions, with established region-specific markers showing the expected spatial distribution (Extended Data Fig. 2b-c). We consolidated these fine-grained clusters into major brain region annotations for all subsequent analyses (Fig. 2b).

**Figure 2.**
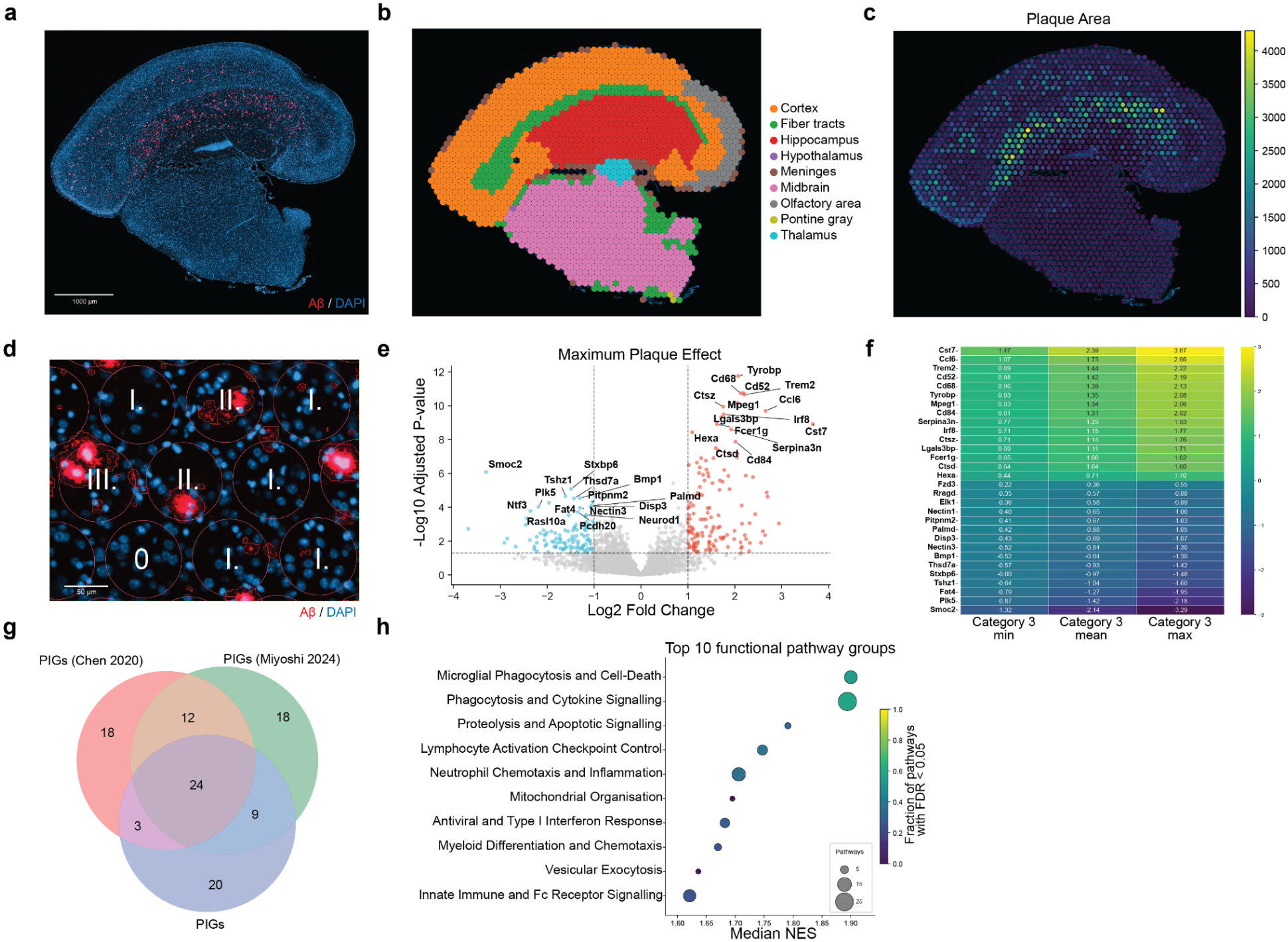
Spatial transcriptomic profiling of amyloid plaque microenvironments in APPswe-PS2 mice. **(a)** Representative coronal brain section from a 7-month-old untreated APPswe-PS2 mouse (15-10b), showing amyloid-β immunofluorescence (red) and nuclear counterstain (blue). Scale bar, 1000 µm. **(b)** Anatomical annotation of the same section. Twenty-six Leiden clusters were consolidated into 10 regions by correspondence with the Allen Mouse Brain Atlas. **(c)** Immunofluorescence-derived amyloid plaque area mapped to Visium spots; colour indicates plaque area (µm²) per spot. **(d)** Higher-magnification view of segmented plaques and Visium spots, with spot diameters scaled 1.25× to include adjacent plaques. Spots I–IV represent plaque-free, low, medium and high plaque burden. Scale bar, 50 µm. **(e)** Volcano plot of plaque-associated differential expression across cortex, hippocampus, thalamus and fiber tracts (4,634 spots, *n* = 4 mice). Pseudobulk counts were analysed with DESeq2 using mean plaque area as a continuous covariate, accounting for region and mouse. Of 4,527 genes entered, 553 were significant (adjusted *P* < 0.05); 137 and 113 had positive and negative effects, respectively, with |log₂ fold change| > 1. **(f)** Model-derived log₂ fold changes for the top 15 positively and negatively plaque-associated genes at minimum, mean and maximum high-plaque levels relative to zero plaque area. **(g)** Overlap between the robustness-filtered 56-gene PIG signature and published PIG sets from Chen et al. (57 genes) and Miyoshi et al. (63 genes), using 4,527 genes as background. Pairwise overlaps were 27 genes with Chen, 33 with Miyoshi and 36 between the two published sets, with 24 genes shared across all three. One-sided hypergeometric *P* values were 2.0 × 10⁻³⁹, 5.2 × 10⁻⁵¹ and 9.7 × 10⁻⁵⁸, respectively. **(h)** Top 10 functional pathway groups from GO Biological Process GSEA ranked by DESeq2 Wald statistic. Terms with FDR < 0.25 were grouped by leading-edge overlap. Dot position indicates median normalized enrichment score, dot size pathway number and colour the fraction with FDR < 0.05.

We next used Aβ immunofluorescence from the same tissue section to quantify plaque area associated with each 55-µm Visium spot (Fig. 2c). Correlating gene expression with the corresponding plaque-area scores across Visium spots identified plaque-correlated genes (PCGs), with *Trem2* emerging as the second most strongly correlated gene with plaque-area score after *Cst7*, a DAM gene implicated in amyloid-driven pathology (Extended Data Fig. 2d).^47^

To complement the spot-level correlation analysis, we stratified Visium spots into four categories based on measured plaque area for pseudobulk differential expression analysis. Category 0 represented plaque-free spots, whereas plaque-positive spots were divided into tertiles of increasing plaque burden: Category 1, 40.2 ± 30.9 µm²; Category 2, 260.1 ± 103.0 µm²; and Category 3, 1158.9 ± 685.2 µm² (mean ± s.d.; Fig. 2d, Extended Data Fig. 2e). Differential expression analysis using these annotations identified plaque-associated transcriptional changes (Fig. 2e,f; Supplementary Table 2). This analysis identified a 56-gene plaque-induced gene (PIG) signature that was consistently recovered among the strongest plaque-associated genes across repeated spot subsampling (Extended Data Fig. 2f). This signature substantially overlapped previously described PIGs in AD mouse models, supporting a conserved response to plaque accumulation (Fig. 2g).^48,49^ Pairwise overlap across all three datasets was highly significant (hypergeometric tests, all *P* < 0.0001), with minor differences likely reflecting variation in mouse model, ST platform, analytical approach and dataset-specific noise.

To elucidate the functional programs associated with plaque-associated transcriptional changes, we performed Gene Set Enrichment Analysis (GSEA; Extended Data Fig. 2g; Supplementary Table 2).^50^ To reduce redundancy, 135 positively enriched canonical pathways were consolidated into 16 broader functional programs on the basis of shared contributing genes (Fig. 2h, Supplementary Table 2). The dominant groups centered around phagocytosis and cytokine signaling (26 pathways; driven by *Trem2*, *Tyrobp*, *Pycard*), and microglial phagocytosis and cell-death (13 pathways; *Itgam*, *Itgb2*, *C1qa*). Two interferon-related groups also emerged: an antiviral type I interferon response (7 pathways; *Ifih1*, *Ifit1*, *Irf7*, *Rsad2*) and interferon-driven leukocyte activation (17 pathways; *Ccl5*, *Aif1*, *Stat1*), alongside a neutrophil chemotaxis and inflammation group (14 pathways; led by *Cxcl10)*. These findings link innate interferon signaling to adaptive immune cell infiltration, a mechanism of increasing interest in AD pathology.^10,13,51–55^

Overall, these analyses established a baseline plaque-associated transcriptional program dominated by phagocytic activation with an accompanying interferon-responsive inflammatory state, providing a reference for assessing perturbations induced by the TREM2/Aβ bispecific antibody.

### A TREM2/Aβ bispecific antibody induces an acute, regionally restricted interferon-linked response

Having characterized the baseline plaque-associated transcriptional landscape, we next examined early transcriptional responses to acute TREM2/Aβ bispecific antibody treatment. Eight-month-old female mice received a single dose (60 mg/kg) 24 h before sacrifice. Aβ plaque IF was integrated with Visium ST as in the baseline analysis, with consecutive sections co-stained for the administered antibody (Fig. 3a). In addition to plaque-associated signals, the bispecific antibody showed reproducible enrichment around the choroid plexus, fimbria and dentate gyrus apex, consistent with early accumulation near the ventricular interface.

**Figure 3.**
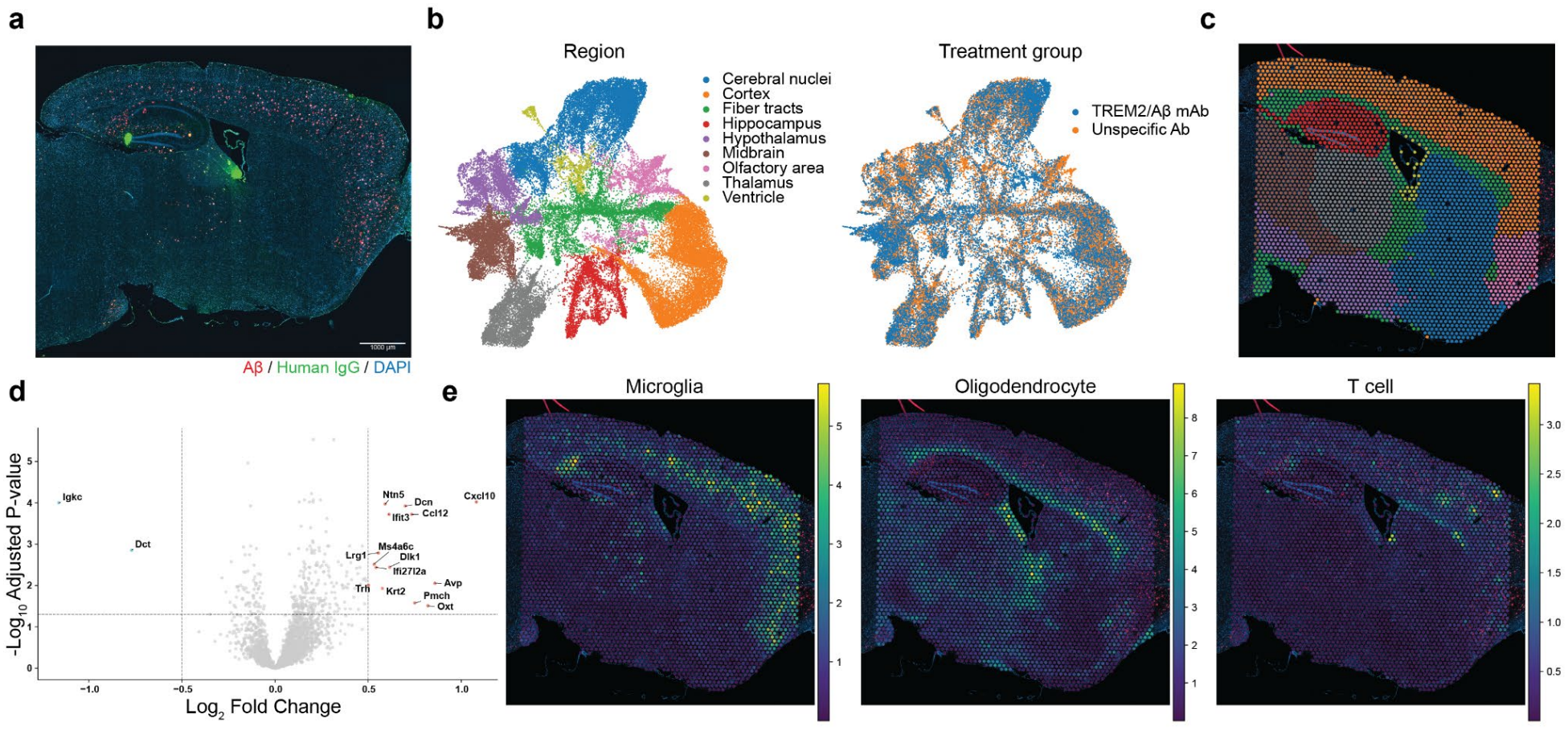
TREM2/Aβ bispecific antibody induces an acute interferon-linked response in the cortex. **(a)** Representative section showing nuclei (DAPI, blue), tissue-bound human antibody (green) and amyloid-β plaques (MOAB-2, red). Scale bar, 1000 µm. **(b)** UMAP embedding of Visium spots from eight treated and seven control APPswe-PS2 mice, coloured by anatomical region (left) and treatment condition (right). **(c)** Spatial map of anatomical annotations in a representative treated section (T13), using the region colours shown in **b**. **(d)** Volcano plot of treatment-associated differential expression across plaque-affected regions (30,576 spots, *n* = 15 mice). Pseudobulk counts were analysed with DESeq2 accounting for mean plaque area and region. Red and blue indicate genes with adjusted *P* < 0.05 and log₂ fold change > 0.5 or < −0.5, respectively. **(e)** Spatial maps of cell2location-estimated microglia, oligodendrocyte and T-cell abundance in representative treated sample T13. Colour intensity indicates the posterior 5th-percentile (q05) abundance estimate per spot, derived using a PS2APP single-cell RNA-seq reference.^65^

After preprocessing and quality control, 53,224 Visium spots were retained from eight APPswePS2 mice treated with TREM2/Aβ (treated group) and seven mice treated with the unspecific Ab (control group; Extended Data Fig. 3a). Unsupervised clustering consistently recovered the major brain regions previously identified in untreated samples, while preserving the expected anatomical organization of the sagittal brain sections (Fig. 3b,c). Treated and control mice showed comparable anatomical-region composition (exact permutation test; total variation distance = 0.063, *P* = 0.51) and were intermixed in the transcriptomic space to the extent expected from inter-mouse variation (kBET acceptance rate = 0.58; permutation-calibrated *P* = 0.71). Thus, the principal structure of the dataset reflected neuroanatomical identity rather than treatment condition.

Applying the plaque-integration pipeline recapitulated the baseline associations between plaque category and gene expression, including for *Cst7* and *Trem2* (Extended Data Fig. 3b). We subsequently performed a pseudobulk differential gene expression analysis across all plaque-affected regions: cortex, hippocampus, thalamus, fiber tracts and olfactory areas. Plaque-associated signatures were preserved across treatment conditions, indicating that the TREM2/Aβ bispecific antibody did not acutely obscure the dominant plaque-driven signal (Extended Data Fig. 3c). We identified a restricted set of dysregulated genes (Fig. 3d, Supplementary Table 3). The downregulated genes included *Dct* and the B-cell-associated gene *Igkc*.^56,57^ The upregulated gene set included immune modulatory and interferon-associated transcripts, including *Cxcl10*, *Ccl12*, *Ifit3* and *Ifi27l2a*, alongside Ms4a6c, a member of the MS4A family associated with microglial responses in AD models.^11,52,58,59^ Additional upregulated genes included vascular and extracellular matrix-associated transcripts, such as *Lrg1* and *Dcn*,^60,61^ and regionally restricted neuronal or neuropeptide-associated genes, including *Ntn5*, *Dlk1*, *Avp*, *Pmch*, *Oxt* and *Trh*.^62–64^ Consistent with these results, GSEA revealed enrichment of defense response to virus (NES = 2.0, FDR = 0.007) and cellular response to type II interferon (NES = 1.98, FDR = 0.008), together with related signatures (Extended Data Fig. 3d and Supplementary Table 3). These results support a coordinated interferon-linked response to the TREM2/Aβ bispecific antibody despite a relatively low number of deregulated individual genes.

Region-by-region analysis revealed limited immune modulation across most brain regions, with the notable exception of the cortex. The cortical response comprised both globally identified interferon-associated genes and additional transcripts, including *Ccl5*, *Usp18*, and *Irf7* (Extended Data Fig. 3e; Supplementary Table 3), pointing to a localized, cortex-driven effect.

Given the prominent cortical response, we next asked whether it reflected immune-cell activation or changes in cell-type composition within 24 h of treatment. We deconvolved each Visium spot to estimate its cell-type composition using a publicly available single-cell dataset from the PS2APP mouse model.^65^ This analysis recapitulated expected spatial patterns, with microglia concentrated in plaque-affected regions and oligodendrocytes along fiber tracts (Fig. 3e, Extended Data Fig. 4). Sparse T cell signals were also predicted near ventricles, blood vessels, meninges and the corpus callosum (Fig. 3e), consistent with reported T cell accumulation in aging and AD mouse models.^13,14^ At the mouse level, only modest treatment-associated differences in predicted cell abundance were detected, including nominal increases in ventricle-associated microglia and T cells that did not remain significant after multiple-testing correction (Extended Data Fig. 3f). Overall, cell-type composition was largely preserved across regions, suggesting that the acute TREM2/Aβ response primarily reflected changes in cellular state rather than major shifts in cell abundance.

The TREM2/Aβ antibody induced a modest, coordinated interferon-linked response that was most prominent in the cortex. However, many 55-µm Visium spots encompass multiple plaques and surrounding non-plaque tissue, potentially obscuring localized responses and motivating higher-resolution profiling of the treatment response.

### TREM2/Aβ bispecific antibody amplifies interferon responses in microglia-enriched plaque niches

To examine individual plaque-associated microenvironments, we profiled a subset of four samples using Visium HD combined with Aβ IF. We defined plaque niches as local transcriptional microenvironments by segmenting individual plaques and aggregating transcriptomic bins within 15 µm of each plaque perimeter (Fig. 4a, Extended Data Fig. 5a). Unsupervised clustering identified six plaque-niche states, of which niches 0 and 1 were the most abundant across the cortex and hippocampus, the major plaque-bearing regions (Fig. 4b, Extended Data Fig. 5b).

**Figure 4.**
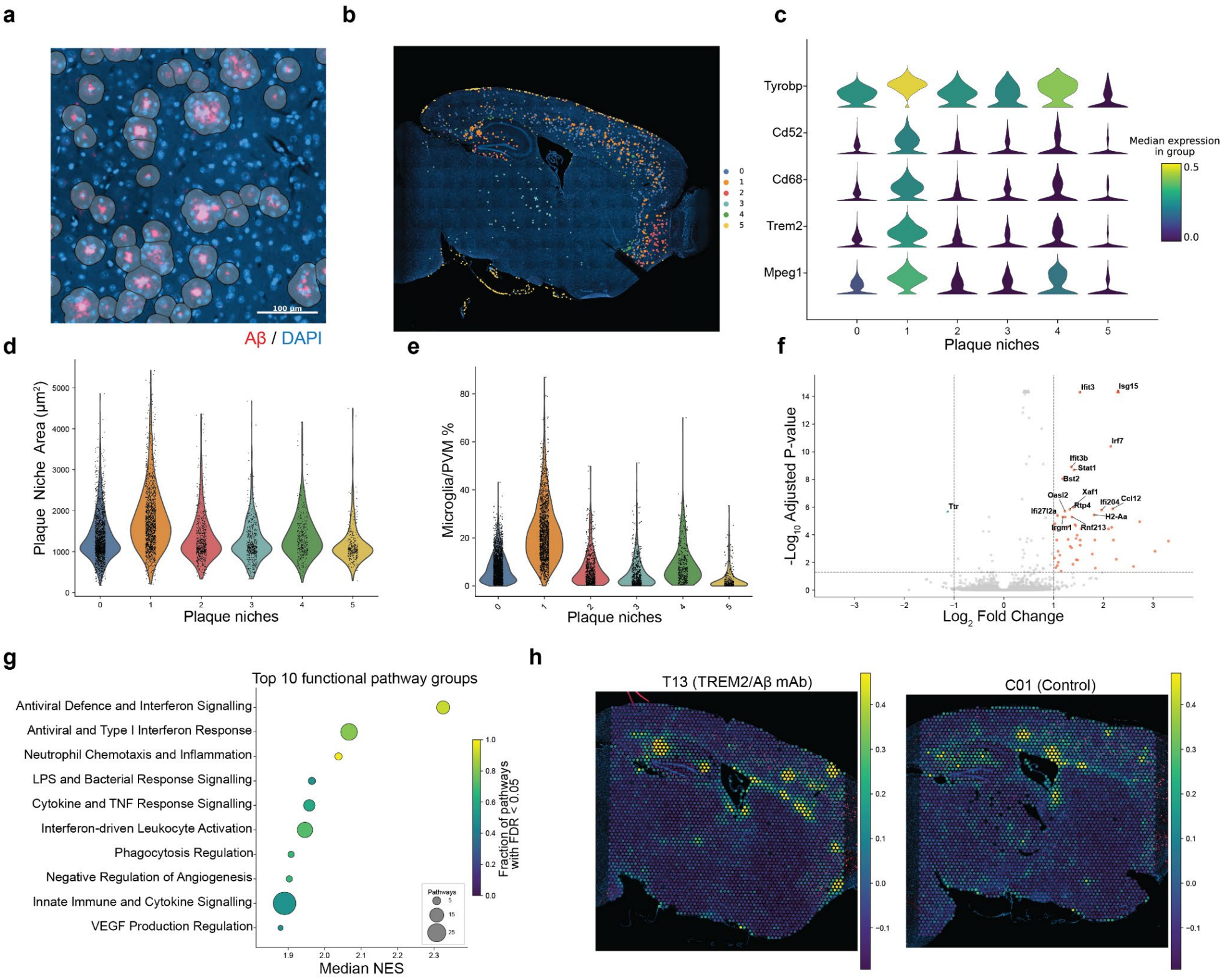
Treatment-induced ISG activation localizes to microglia-enriched plaque niches. **(a)** Representative immunofluorescence image of a sagittal mouse brain section (sample T13, treated) with segmented amyloid plaques outlined. Scale bar, 100 µm. **(b)** Spatial map of Leiden-derived plaque niches (resolution 0.3) overlaid on the tissue image of a representative control sample (C09). Each plaque is coloured by its assigned cluster identity. **(c)** Stacked violin plot showing scaled expression of top PIGs (*Cst7*, *Ccl6*, *Trem2*, *Cd52*, *Cd68*) across plaque niches. **(d)** Violin plot of plaque niche area (µm^2^), showing size variation across plaque niche subtypes. **(e)** Violin plot of estimated microglia/perivascular macrophage (PVM) abundance per plaque niche, derived from cell2location deconvolution. **(f)** Volcano plot of pseudobulk differential gene expression (pyDESeq2) between treated and control conditions in plaque niche 1. Genes with adjusted *P* < 0.05 and |log_2_FC| > 1 are highlighted in red (upregulated) and blue (downregulated). **(g)** Dotplot of the top 10 functional pathway groups from gene set enrichment analysis (GSEA prerank, GO Biological Process 2023) on niche 1 treated-versus-control Wald statistics. Pathways were grouped by Louvain community detection on a Jaccard similarity graph of leading-edge genes (threshold ≥ 0.20). Dot position on the x-axis indicates median normalised enrichment score (NES), dot size is proportional to the number of constituent GO terms, colour intensity reflects the fraction of member pathways with FDR < 0.05. **(h)** Spatial maps of the Visium HD-derived upregulated gene signature score in representative treated (T13) and control (C01) Visium samples. The signature comprises 51 genes significantly upregulated in treated versus control Visium HD samples (adjusted *P* < 0.05, log_2_FC > 1).

Top PIGs, including *Tyrobp* and *Trem2*, showed distinct expression across niches, with niche 1 exhibiting the highest overall PIG signal (Fig. 4c). Differential gene expression analysis revealed that niche 1 was characterized by a myeloid inflammatory signature, including *C1qa*, *Hexb*, *Tyrobp*, *Ctss*, and *C1qb*, whereas the remaining niches were predominantly defined by neuronal and region-specific genes (Extended Data Fig. 5c). To determine whether this molecular signature reflected differences in local cellular composition, we deconvolved plaque niches using an independent, well-annotated single-cell reference dataset.^66,67^ This analysis revealed distinct cell-type compositions across plaque niches, with niche 1 showing markedly increased microglial abundance relative to all other niches (all Holm-adjusted *P* < 0.001; Fig. 4e and Extended Data Fig. 5d, Supplementary Table 4). Niche 1 was also associated with larger area than all other niches, with plaque size defining the separating morphology (geometric mean ratios, 1.29–1.52; all Holm-adjusted *P* < 0.001; Fig. 4d, Extended Data Fig. 5e, Supplementary Table 4). Microglial abundance also increased with plaque size; however, niche 1 remained enriched after adjustment for plaque area (≥2.2-fold relative to all other niches, all Holm-adjusted *P* < 0.001; Extended Data Fig. 5f). Based on these distinguishing molecular and morphological features, we designated niche 1 as the microglia-enriched plaque niche.

We next evaluated the treatment effect independently within each plaque niche. While most plaque niches showed only limited transcriptional changes (Supplementary Table 4, Extended Data Fig. 5g), the microglia-enriched niche exhibited a markedly upregulated transcriptional program upon treatment, indicating a localized rather than uniform transcriptional response. This signature encompassed the majority of the interferon-stimulated genes (ISGs) identified in our previous Visium analysis of the cortex, including *Irf7*, *Cxcl10*, *Ccl12*, *Ccl5*, *Ifit3*, and *Ifi27l2a*, alongside additional interferon-associated genes such as *Isg15* and *Stat1* (Fig. 4f). Subsequent GSEA corroborated these findings, confirming that the upregulated signature represents a robust interferon response (Supplementary Table 4, Extended Data Fig. 5h). Grouping the 292 positively enriched GO terms into 36 functional programs further revealed chemotactic and inflammatory responses alongside phagocytosis-related signaling (Supplementary Table 4, Fig. 4g). Thus, our Visium HD analysis resolved the broader upregulated transcriptional program and localized the treatment-associated interferon response to microglia-enriched plaque niches.

To evaluate the broader spatial distribution of this upregulated signature, we mapped it across the full cohort of Visium samples. The signature showed a multifocal expression pattern in both groups, with higher average scores after treatment across brain sections and in plaque-positive regions, although these differences did not reach statistical significance (Hedges’ *g* = 0.50–0.61; Fig. 4h, Extended Data Fig. 6 and Supplementary Table 3). Because plaque niches differed in their anatomical distribution, we repeated clustering after accounting for regional variation to assess whether additional plaque-associated transcriptional states could be resolved. We therefore refined plaque-niche clustering while accounting for regional origin (Extended Data Fig. 5i). This analysis resolved a distinct interferon-high plaque niche, characterized by *Ifit3*, *Stat1*, *Isg15*, *Irgm1* and *Oasl2* expression, which was predominantly represented in treated samples (Extended Data Fig. 5j–k). Its low abundance in controls precluded a meaningful within-niche treatment comparison. Among the remaining niches, treatment-associated ISG upregulation was again most pronounced in the niche enriched for microglial transcriptional signatures (Supplementary Table 4, Extended Data Fig. 5l).

Together, these results reveal a spatially heterogeneous treatment-associated ISG response, preferentially amplified within plaque niches enriched for microglial transcriptional signatures. However, because this spatial framework does not provide true single-cell resolution, the cellular contributors and cell states underlying this response remained unresolved.

### Multifocal interferon-responsive glial–immune hubs reveal a plaque-associated immune network

Based on this focal, *Cxcl10*-enriched ISG signature, we constructed a conceptual model integrating known interferon-responsive glial states and immune-cell communication pathways (Fig. 5a).^10,11,13,14,68^ Treatment-upregulated genes were strongly enriched for published interferon-responsive microglial, astrocytic and oligodendrocytic signatures (102–213-fold enrichment, all Holm-adjusted *P* < 0.0001; Fig. 5b).^14,68^ Spatial mapping revealed a multifocal pattern in which the glial signatures and predicted T cell abundance co-localized with the treatment-induced response, with significant positive spatial cross-correlation across all 15 tissue sections (Lee’s L, all within-sample Holm-adjusted *P* < 0.001; Extended Data Fig. 7a, Supplementary Table 3).

**Figure 5.**
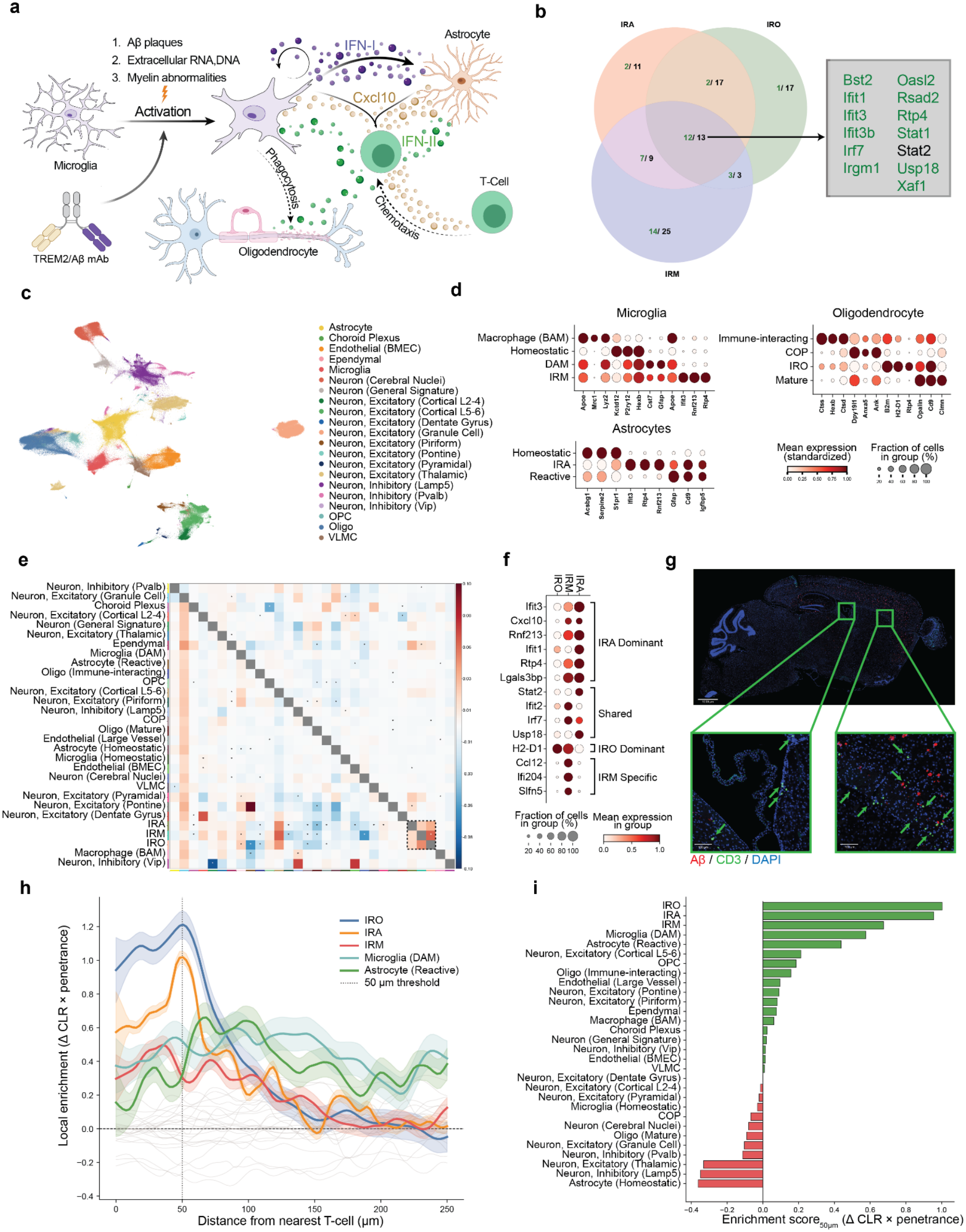
Treatment-induced interferon-responsive glial states are spatially associated with CD3⁺ T cells. **(a)** Working model of the treatment-enhanced interferon-response cascade, initiated by microglial activation and propagating to interferon-responsive glial states. **(b)** Overlap of 51 Visium HD treatment-upregulated genes with published interferon-responsive astrocyte (IRA), oligodendrocyte (IRO) and microglial (IRM) signatures (102–213-fold enrichment; one-sided hypergeometric tests, all Holm-adjusted *P* < 3 × 10⁻³³). **(c)** UMAP embedding of Xenium-profiled cells from five samples, coloured by broad cell type annotation. **(d)** Top three marker genes for astrocyte, microglial and oligodendrocyte subtypes, ranked by Wilcoxon z-score. **(e)** Differential neighborhood enrichment between treated and control samples. Colour indicates treatment–control differences in enrichment z-scores (red, treatment-enriched; blue, control-enriched). Asterisks denote significant pairwise differences (permutation test, *P* ≤ 0.05). Cell types are ordered by hierarchical clustering with optimal leaf ordering. **(f)** Expression of treatment-response interferon signature genes across Xenium-defined IRM, IRA and IRO states, grouped by state specificity. State-specific genes were detected in >20% of cells in one state only; state-dominant genes were detected in multiple states but showed >0.5-unit higher mean expression in the dominant state than in the next-highest state. **(g)** Representative sagittal section from treated mouse T13 showing amyloid-β (MOAB-2), CD3 and DAPI. Enlarged views show CD3⁺ T cells near the ventricle and corpus callosum (arrows). Scale bars, 1 mm (whole section) and 100 µm (enlarged views). **(h)** Distance-resolved penetrance-weighted centred log-ratio (CLR) enrichment around CD3⁺ T cells in treated mouse T13. The five cell types most enriched at 50 µm are highlighted; lines show fitted enrichment profiles, shading 95% predictive intervals and the dotted line the 50-µm threshold. **(i)** Mean cell-type enrichment within 50 µm of CD3⁺ T cells across three animals (T13, T02 and C06) meeting the minimum expected interferon-responsive cell count criterion (see Methods), calculated as proximal-minus-distal CLR enrichment weighted by penetrance.

Although these Visium-based analyses localized the interferon response and inferred its cellular contributors, they could not directly identify individual responding cells or resolve their spatial relationships. To resolve these interferon-responsive cell states and their spatial organization, we analyzed five samples using Xenium ST with a 347-gene panel. This single-cell resolution platform enabled the identification of all major CNS cell types and delineation of IRM, IRA and IRO states using published interferon-responsive gene signatures (Fig. 5c-d; Extended Data Fig. 7b-c). Interferon-responsive cell states showed a distinct spatial co-localization pattern across samples (Extended Data Fig. 7c). The analysis further suggested a treatment-associated increase in co-localization among these populations, most notably between IRM and IRO states (Fig. 5e).

We next evaluated the distinct contributions of individual interferon-responsive cell states to the treatment-induced gene program (Fig. 5f). The IRM state expressed the broadest profile of upregulated genes, characterized by preferential expression of *Ccl12*, *Slfn5*, and *Ifi204*. Although IRA cells shared many interferon-associated transcripts with IRM cells, their higher expression of several signaling genes, including the T cell chemoattractant *Cxcl10*, supported the proposed model of astrocytic amplification following the initial microglial response. In contrast, the IRO response was more selective, with upregulation restricted primarily to the murine major histocompatibility complex class I heavy chain molecule *H2-D1*.

Because low T cell abundance and targeted panel coverage precluded transcriptomic detection by Xenium, we performed CD3/Aβ immunostaining on serial sections, confirming sparse parenchymal T cell infiltrates (Fig. 5g). To map the cellular architecture of the T cell microenvironment, we co-registered the CD3-immunostained serial sections with the Xenium data. Spatial proximity analysis revealed a significant enrichment zone within a 50 μm radius of infiltrating T cells (Fig. 5h). This T cell-proximal niche was enriched for interferon-responsive states, together with DAM and reactive astrocytes, supporting a localized interplay between peripheral immune cells and the activated glial environment (Fig. 5h-i).

In summary, our multimodal spatial framework reveals that acute TREM2/Aβ antibody treatment elicits a modest but spatially coordinated interferon response specifically localized to microglia-enriched plaque niches. At single-cell resolution, this response resolves into focal ISG-high microenvironments characterized by elevated *Cxcl10* expression, interferon-responsive glia, and sparse T cell infiltrates, delineating a distinct plaque-associated interferon signaling axis.

## Discussion

Clinical development of stalk-region targeting TREM2 agonist antibodies, such as AL002 and DNL919/ATV:TREM2, has highlighted significant challenges in achieving therapeutically safe receptor activation in AD due to broad cell binding and unwanted receptor cross-linking.^31,35,41^ To address these safety concerns and focus effects on plaque-associated microglia, we engineered an Fc-effector-silenced TREM2/Aβ bispecific antibody targeting the ligand-binding IgV domain. In vitro the antibody induced low-to-moderate TREM2–DAP12 reporter activation and promoted TREM2- and Aβ-dependent bead uptake (Fig. 1 and Extended Data Fig. 1). However, variable acute amyloid uptake and a chronic reduction in plaque burden restricted to the thalamus left its in vivo mode of action unresolved. We therefore used spatial transcriptomics to examine treatment-associated responses within amyloid plaque niches.^15–17^

Interferon-linked pathways were already detectable in naïve APPswePS2 brains alongside the dominant plaque-associated programs of glial activation and phagocytosis (Fig. 2h). The multifocal ISG-high regions may therefore reflect pre-existing hubs of interferon-responsive glia and sparse T cells. Our findings suggest that acute TREM2/Aβ antibody administration preferentially amplifies the upstream microglial component of this response in microglia-enriched plaque niches (Fig. 5a). Variation in baseline T cell-associated niches could therefore contribute to differences in interferon-signature magnitude across samples (Extended Data Fig. 6) and may partly explain variable effects measured in the MX04 in vivo amyloid uptake paradigm (Fig. 1f,g). Interferon-responsive states have been associated with amyloid pathology and aging-related myelin abnormalities in mouse models and human tissue.^10,11,13,14^ Although nucleic acid–containing Aβ aggregates can induce these states in mice,^10^ the molecular pathways linking TREM2 and interferon activation remain incompletely understood.

The TREM2/Aβ antibody primarily modulated microglial programs, as indicated by cortical *Ccl12* upregulation (Extended Data Fig. 3e), bispecific antibody response tied to microglia-enriched plaque niches (Fig. 4f), and significant overlap with published IRM marker genes (Fig. 5b). However, the TREM2-dependence of the IRM state remains controversial,^14^ whereas current literature suggests that *Trem2* deficiency impairs IRA induction^68^ and depletes infiltrating CD8^+^ T cells.^11,14^ In this model, early microglial cytokine signaling could precede astrocyte-derived chemokine production, including CXCL10, which may help shape local T cell recruitment (Fig. 5f).

In vitro uptake assays lack the cellular interactions and inflammatory context of plaque niches. In vivo, interferon signaling dominated the acute transcriptional response despite evidence of phagocytic programs (Fig. 4g). Chronic dosing was associated with lower plaque burden in the thalamus, which lacked the multifocal interferon signature, but had no clear effect on plaque burden in the cortex or hippocampus, where the signature was evident (Figs. 1i and 4h). Regional differences in plaque burden and baseline TREM2 expression may contribute to this variation, as responses to TREM2 agonism can depend on receptor abundance.^69^ Similarly, reported interferon-modulating interventions do not necessarily alter amyloid plaque load,^10,13,70^ whereas IRM states have been linked to phagocytic remodeling and myelin abnormalities,^13^ which can counteract the beneficial Aβ uptake in the impacted regions.^71^ Thus, the effect of our bispecific antibody is likely niche-specific, governed by local TREM2 expression,^69^ plaque load, myelin integrity,^13,14,71^ and T cell engagement.

Interferon-associated microglial responses have been reported across diverse therapeutic approaches targeting amyloid or TREM2, including lecanemab, the TREM2 agonist antibodies ATV:TREM2 and hT2AB, and the small-molecule TREM2 modulator VG-3927.^35,72–76^ In these settings, however, the interferon signature generally represents a secondary component of broader microglial responses involving phagocytosis, metabolic activation or proliferation.^35,72–74^ Studies with ATV:TREM2 and VG-3927 further suggest that this response is shaped by both amyloid pathology and pharmacological engagement.^35,72^ In contrast, with our TREM2/Aβ antibody the interferon program predominated in the acute microglial transcriptional response within plaque-associated niches. Together, these observations suggest that the plaque-associated context that constrains the activity of our bispecific antibody also shapes the IRM response.

The potential clinical relevance of this response is supported by strong *Cxcl10* upregulation in microglial and astrocytic states (Fig. 5f), as CXCL10–CXCR3 signaling has been implicated in T cell infiltration in human Aβ accumulation neuroimmune models.^51^ In post-mortem AD tissue from patients treated with lecanemab (passive immunotherapy) or AN1792 (active immunotherapy), glial interferon signatures were stronger in regions with limited therapeutic effect and weaker where plaque clearance was greatest.^77^ Together with our findings, these observations suggest that an enhanced interferon phenotype reflects a spatially heterogeneous, potentially maladaptive pharmacodynamic response.

Whether acute TREM2/Aβ engagement elicits comparable responses in human AD remains to be established. Nevertheless, the convergence between our findings and interferon-associated signatures reported in human tissue and human model systems supports the translational relevance of this pathway.^18,51,74,77^ A single time point cannot establish causality or the direction of cell–cell signaling in our proposed model (Fig. 5a). Testing this sequence will require further experiments. Despite the small Xenium and Visium HD cohorts, the interferon response was consistent across platforms, supporting the robustness of the signal. Larger, higher-plex spatial studies will enable further validation of these findings at cellular resolution.

In summary, we investigated how localized TREM2 engagement shapes microglial states at amyloid plaques using a TREM2/Aβ bispecific antibody. Interferon signaling dominated the acute transcriptional response to TREM2/Aβ treatment in microglia-enriched plaque niches, with less prominent changes in phagocytic programs. These findings highlight the importance of the local plaque microenvironment when evaluating TREM2-directed therapies.

## Methods

### Generation and engineering of a TREM2/Aβ bispecific antibody

#### Bispecific TREM2/Aβ antibody

The bispecific TREM2/Aβ antibody was generated in a 1+1 CrossMab format.^40^ To generate bispecific, bivalent antibodies (cross-mAbs) four expression plasmids were used for providing the coding sequences of the light and heavy chains. A normal IgG is formed by two identical pairs each comprising one light chain (VL-CL) and one heavy chain (VH-CH1-hinge-CH2-CH3). A Cross-mAb is formed by four different polypeptides, whereof one is a domain exchanged heavy chain with “cys-knob” mutations T366W and S354C (HC(k), VH(1)-CL-hinge-CH2-CH3(k)), one is a heavy chain with “cys-hole” mutations T366S, Y407V and L368A and Y349C (VH(2)-CH1-hinge-CH2-CH3(h)), one is a light chain (VL-CL) and one is a domain-exchanged light chain (VL-CH1).^40^

One Fab arm was derived from a modified version of gantenerumab and targeted fibrillar Aβ,^42^ whereas the second arm targeted human TREM2. The original human TREM2-specific antibody was generated by immunizing human IgG locus transgenic rabbits with recombinant human soluble TREM2.^78^ Epitope mapping identified binding to amino acids 41–46 within the extracellular Ig V-like domain of TREM2, with cross-reactivity to mouse TREM2. PGLALA mutations were introduced into the Fc domain to abrogate Fc-mediated effector function.^79^ A non-targeting human IgG-PGLALA antibody derived from the DP47 germline, with no binding to Aβ or TREM2, was used as a nonspecific control (unspecific Ab). An overview of all in this paper described antibodies including a reference TREM2 antibody binder is provided in Supplementary Table 1.

#### Transient Antibody Production

The antibodies were produced by transient transfection of human embryonic kidney 293-F cells using the FreeStyle^TM^ 293 Expression System according to the manufacturer’s instruction (Invitrogen). Briefly, suspension FreeStyle^TM^ 293-F cells were cultivated in FreeStyle^TM^ 293 Expression medium at 37 °C/8 % CO2 and seeded in fresh medium at a density of 1-2 x 1E6 viable cells/mL on the day of transfection. DNA293fectin^TM^ complexes were prepared in Opti-MEM I medium (Invitrogen, USA) using 325 µL of 293fectin^TM^ (Invitrogen) and a total of 250 µg of the respective plasmid DNA in a 1:1 or 1:1:1:1 molar ratio for a 250 mL final transfection volume. Antibody containing cell culture supernatants were harvested 7 days after transfection.

#### Purification of Recombinant Antibodies

The antibody-containing cell culture supernatant was filtered and purified by two chromatographic steps. Antibodies were captured by affinity chromatography using HiTrap MabSelect^TM^ SuRe^TM^ (Cytiva) equilibrated with PBS (equilibration buffer, 1 mM KH2PO4, 10 mM Na2HPO4, 137 mM NaCl, 2.7 mM KCl, pH 7.4). Unbound proteins were removed by washing the chromatography material with an equilibration buffer. The antibody was recovered by elution with a solution comprising 100 mM Na-Acetate, pH 3.0. Immediately after elution, the eluted solution was adjusted to pH 6.0 with 2 M Tris-base, pH 9.0. Size exclusion chromatography on Superdex 200^TM^ (Cytiva) was used as the second purification step. The size exclusion chromatography was performed using 20 mM histidine buffer, 0.14 M NaCl, pH 6.0. Antibody-containing solutions were stored at −80° C.

### Cellular experiments

#### Aβ1–42 peptide-coated bead uptake assay

Aβ_1–42_-coated pHrodo beads were generated using 1-µm amidine latex beads (Invitrogen, cat. no. A37322). Beads (100 µl of a 4% w/v suspension) were washed with 1 ml PBS without Ca²⁺ and Mg²⁺ (PBS−/−) and centrifuged at 16,000g for 5 min. The bead pellet was resuspended in 50 µl PBS−/−, followed by addition of 100 µl Aβ_1–42_ peptide (AnaSpec, cat. no. AS-20276) at 1.25 mg ml⁻¹ in PBS−/−. Beads were incubated overnight at 37 °C and subsequently centrifuged at 16,000g for 5 min.

The Aβ_1–42_-coated beads were washed once with 1 ml PBS and resuspended in 100 µl PBS−/−, pH 8.35. pHrodo Red succinimidyl ester (20 µl of a 1 mg ml⁻¹ solution in DMSO; Invitrogen, cat. no. P36600) was added, and beads were incubated for 1 h at room temperature protected from light. Beads were then centrifuged at 16,000g for 5 min, washed once with 1 ml PBS−/− and centrifuged again at 16,000g for 5 min. The final pellet was resuspended in 1 ml PBS−/− and stored at 4 °C protected from light. Bead concentration was determined by comparison with a previously calibrated bead preparation.

Human monocytic leukemia THP-1 cells (ATCC, cat. no. TIB-202) were used as phagocytic effector cells. Aβ1–42-coated beads were labeled with the pH-sensitive fluorophore pHrodo Red, whose fluorescence increases following internalization into acidic intracellular compartments, enabling microscopic quantification of bead uptake.

Human Leukemia THP-1 cells Culture Medium Components: RPMI-1640, Glutamax (90%, Gibco, cat. no. 61870), Hi FBS (10%, Gibco, cat. no. 10500), 2-Mercaptoethanol (50 uM, Gibco, cat. no. 21985), Pen-Step 1x. The non-adherent THP-1 cells are kept in Culture to maximal 1.2×10^6^ cells/mL density and maximal Passage 25. The cells were collected, centrifuged, resuspended in fresh culture medium, counted, diluted to a cell density of 5 ×10^5^ cells/mL and finally seeded as 70 uL/well (35000 cells/ well) in a 96 clear view well Black Plate (Greiner, cat. no. 655090). Antibodies were tested in a fivefold serial dilution series at final concentrations ranging from 0.128 pM to 2 nM, with two technical replicates per concentration

A 8×10^7^ beads/mL Aβ_1–42_ pHrodo Beads Cell Culture Medium solution was prepared and 5 uL/well were added to the antibody-cells suspension (final 4×10^5^ beads/well, cell/beads ratio 1:10, bead stock concentration measured by flow cytometry). The plate was centrifuged at 1200 rpm for 2 min and placed in the Incucyte SX5 device at 37°C, 5% CO2 for longitudinal bright field Image and Orange Fluorescence recording over 24 hours, every hour, using the cell by cell Incucyte analysis module.

Individual cells were identified by image segmentation and the red fluorescence intensity associated with each identified cell was quantified. Cells exceeding a predefined red-fluorescence intensity threshold were classified as High Red Intensity cells. The threshold for detection was set relative to baseline bead uptake. Phagocytic activity was expressed as the percentage of High Red Intensity cells among all identified cells:

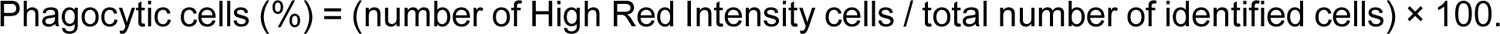

For dose-response experiments, an 16-h incubation time was used as the primary endpoint. Where indicated, phagocytic activity was normalized to the mean response of untreated (no-antibody) control wells according to:

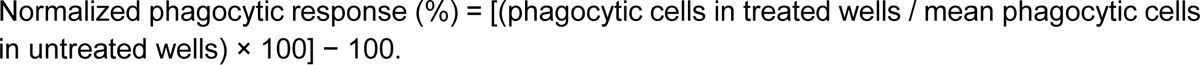

Accordingly, the untreated control was defined as 0% change, whereas positive values represent an increase in the proportion of cells exhibiting pHrodo-positive bead uptake relative to untreated cells. Dose-response curves generated from the normalized phagocytic response were used to determine antibody potency and maximal activity.

#### TREM2–DAP12 NFAT luciferase reporter assay

TREM2 signaling was assessed using Jurkat NFAT–luciferase reporter cells stably expressing human TREM2 and DAP12 (Jurkat_PHOPY_LUC2_NFAT_TREM2_DAP12 clone B11). The reporter cells were generated from the Jurkat_PHOPY_LUC2P_NFAT-RE parental line (Promega, cat. no. J1601) by transfection with stable transfection with a PiggyBac vector encoding human TREM2 and DAP12 followed by clonal selection. Cells were maintained in suspension in RPMI-1640 medium (Gibco, cat. no. 31870) supplemented with 10% heat-inactivated FBS, 2 mM GlutaMAX (Gibco, cat. no. 35050), 0.1 mM non-essential amino acids, 1 mM sodium pyruvate (Gibco, cat. no. 11360), 200 µg ml⁻¹ hygromycin and 0.25 µg ml⁻¹ puromycin. Cells were maintained below a density of 2 × 10⁶ cells ml⁻¹.

Collagen I-coated 96-well plates (Invitrogen, cat. no. A11428-03) were coated with Aβ1–42 (AnaSpec, cat. no. AS-20276) diluted in PBS without Ca²⁺ and Mg²⁺ (PBS−/−) to 12.5 or 50 µg ml⁻¹, as indicated. Aβ1–42 solution (40 µl per well) was added and plates were incubated overnight at 37 °C and 5% CO₂. For Aβ-negative control conditions, wells received an equivalent volume (40 µl) of PBS−/−.

Following coating, the Aβ1–42 solution was removed without washing. Antibodies were prepared as two-fold serial dilutions in cell culture medium at concentrations ranging from 15.63 to 1,000 nM and added at 50 µl per well. Control wells received culture medium alone. Plates were incubated for 2 h at room temperature with shaking at 800 rpm to allow antibody binding to immobilized Aβ. Antibody solutions were subsequently removed, and wells were washed twice with prewarmed cell culture medium.

Jurkat TREM2–DAP12 NFAT reporter cells were collected, counted and resuspended at 4 × 10⁶ cells ml⁻¹ in culture medium. Cells were added at 2 × 10⁵ cells in 50 µl per well and incubated overnight at 37 °C and 5% CO₂.

NFAT-dependent luciferase activity was quantified using the ONE-Glo EX Luciferase Assay System (Promega, cat. no. E8130). ONE-Glo EX reagent was prepared immediately before use according to the manufacturer’s instructions and equilibrated to room temperature. Reagent (50 µl) was added directly to each well, followed by shaking at 800 rpm for 10 min at room temperature. Cell lysate (50 µl) was transferred to a white half-area 96-well OptiPlate (PerkinElmer, cat. no. 6002290), and luminescence was measured using an EnVision multimode plate reader. Reporter activity was reported as raw relative light units (RLU). Data represent two independent experiments (i.e. at 12.5 µg/ml and 50 µg/ml, respectively) with three technical replicates per condition.

### Mice

APPswePS2 transgenic mouse line (Roche) [ILAR: B6.D2-Tg(Thy1-APPswe, Prnp-PSEN2*N141I)152Laoz], expresses human APP with the Swedish mutations K670N and M671L under the control of the mouse Thy1 promoter. It also expresses human PS2 with the N141I mutation driven by the prion promoter. These mice develop amyloid plaques around 5-6 months of age especially in the cortex, hippocampus and thalamus.^80^ Mice were maintained in a 12-hour light-dark cycle and with food available *ad libitum*. Studies were conducted in 6- to 8-month-old female mice, an age at which sufficient plaque accumulation occurs. Due to the development of seizures and increased stress sensitivity in males, they were excluded from these experiments. *In vivo* procedures adhered to 3R principles and local regulations. The study protocol was endorsed by a Roche internal review board and by the local animal welfare authorities of the Canton Basel-Stadt, Switzerland.

### In vivo plaque decoration experiment

#### Antibody administration and tissue collection

In the plaque decoration experiment, 6 months old APPswePS2 mice received a single intraperitoneal injection (i.p.) at 60 mg/kg of TREM2/Aβ bispecific antibody or vehicle. Animals were sacrificed at 7, 14 or 21 days post-injection. At each time point, two mice received the TREM2/Aβ bispecific antibody (n = 2), and one mouse received vehicle (n = 1). 15 min prior euthanasia, mice were injected with an antibody containing a cynomolgus Fc in order to assess quality of transcardial perfusion in the brain, Mice were then terminated with 150 mg/kg Ketamine-HCl (Ketasol® 10%) + 7 mg/kg Xylazin (Xylasol® 2%), i.p. Then the mice were transcardially perfused with PBS via the left ventricle. Brains were collected and dissected longitudinally in two hemispheres both snap-frozen on dry ice. Sectioning of fresh frozen hemispheres was performed using a cryostat. Sections were cut at 10 µm thickness. 2 consecutive sections were mounted on the same slide and stained.

#### Staining and image acquisition

One histological slide per mouse (two consecutive sections mounted on the same slide) was stained and analyzed. Four unstained sections were used as autofluorescence controls. Slides were stored at −20°C until staining. They were thawed for 15 minutes at room temperature and fixed in 4% PFA/PBS solution for 15 minutes at room temperature by immersion in a coplin jar. Following a 5-minute wash in PBS, slides were placed in Thermo Scientific™ Shandon™ Plastic Coverplates cat. no. 72110033) and washed in PBS Tween20 0.01% solution before a 30-minute blocking step at room temperature in PBS with 1% Bovine Serum Albumin (BSA), 1% Ovalbumin (OVA), 1% Normal goat serum (NGS), and 0.01% Tween20. To directly label the systematically injected antibody, a secondary antibody against human IgG Alexa Fluor488 (goat anti-human AF488, cat. no. A11013, Invitrogen) was used at 10 µg/mL in the blocking buffer. To detect amyloid plaques, MOAB2 antibody conjugated with AF647 (MOAB2 AF647, NOVUS cat. no. NBP-13075AF647) was co-incubated with the secondary antibody for 1.5h at RT at 6.25 ug/ml. After three washes in PBS-Tween20 0.01% and a brief wash in deionized water, sections were incubated for 30 minutes at room temperature with a CuSO₄ Tween20 0.01%-PBS solution for autofluorescence quenching. Nuclei were stained with a 1 µg/mL DAPI solution in PBS for 3 minutes, and sections were coverslipped using ProLong™ Gold Antifade Mountant Gold (without DAPI, cat. no. P36930).

Slides were imaged with a whole slide scanner (Olympus VS200) using a 20x/0.75 N.A. objective (0.33 um/pixel). Images were saved in a .vsi format and viewed using the Olyvia Software (Version 2.3). Z-stack acquisition consisted of 5 layers with a step size of 1.34 µm, including one layer below and three layers above the determined focus plane.

#### Image processing and quantitative analysis

The image analysis was performed using the proprietary software VIS (version 2021.09, Visiopharm, Denmark). Firstly, Cortex, Hippocampus and Thalamus were annotated and analyzed as separate Regions of Interest (ROI). Within the ROI, an intensity threshold was defined for each channel (FITC for TREM2 antibody and Cy5 for amyloid plaque) and the image was binarized. Main readouts selected were based on area coverage of positive pixels for each channel and colocalizing pixels, normalized to the total area of the ROI (Relative Area Occupancy). Integrated Mean Fluorescence Intensity (MFI) was also calculated by averaging the intensity values of all pixels normalized to the ROI area. The following readouts were implemented: Mean fluorescence intensity for anti-Hu IgG/MOAB2 signal colocalization, area covered by anti-Hu IgG on plaque and area of MOAB2 (to check on plaque load); area of colocalization between anti-huIgG and MOAB2 signal.

### In vivo MX04-based amyloid uptake studies

#### MX04 labeling and flow cytometry

Female APP/PS2 transgenic mice (8 months old) were used to assess microglial amyloid uptake *in vivo*. For the dose–response study, mice received a single i.p. injection of TREM2/Aβ bispecific antibody at doses of 7, 20, or 60 mg/kg (n=8/8/7). Control mice received a single i.p. injection of a non-targeting Fc-silent antibody (60 mg/kg, n=7). All mice were sacrificed 7 days post-dosing. For the time-course study, mice were administered a single i.p. injection of either TREM2/Aβ bispecific antibody or non-targeting Fc-silent antibody (DP47-PGLALA) at 60 mg/kg and sacrificed at 7, 14, or 21 days post-injection. Following exclusion of individual animals, the final numbers of biological replicates were n = 5/8/7 for the TREM2/Aβ-treated groups and n = 6/5/5 for the control groups, respectively, across the three time points. To label amyloid plaques *in vivo,*^45^ Methoxy-X04 (MX04; 5 mg/kg, i.p.; cat. no. 4920; Tocris Bioscience) was administered to all animals 16 hours prior to tissue harvesting. Brains were harvested and split into two hemispheres. One hemisphere was snap-frozen on dry ice, while the remaining hemisphere was placed in ice-cold HBSS (Gibco™ HBSS, cat. no. 14175095) and immediately processed for microglial isolation and flow cytometry to quantify MX04 uptake. Cerebellum was cut out from the hemisphere and discarded. The rest of the hemisphere was finely minced using a scalpel, sequentially homogenized with needles of decreasing gauge and subjected to enzymatic digestion using 1 mg/ml dispase/collagenase (Roche, cat. no. 10269638001) supplemented with 20 U/ml of DNAse (Sigma, D4527) at 37°C. The whole procedure, up to the microglia isolation, is not exceeding 25 minutes. Following filtration and centrifugation (1200 rpm, RT, 8 min), the resulting cell suspension was loaded onto a 2-layer PerColl™ gradient (30% and 45% PerColl™, Sigma cat. no. P1644, in PBS). Subsequent to additional centrifugation (2600 rpm, 25 min, RT), cell debris were removed and cells were collected from the 30%-45% layer interface. The cells were resuspended and washed with cold FACS buffer (0.2%BSA in PBS), blocked with mouse Fc Block (Purified rat anti-mouse CD16/CD32 (Mouse BD Fc Block, Clone 2.4G2, BD Pharmingen, 553142) for 10 min on ice. The cells were then stained with fluorescent labeled leukocyte markers for analysis, including CD45 (anti-M0 CD45.2 eBioscience FITC Clone 104, Invitrogen, 11-0454-85) to include all leukocytes, CD11b (anti-mouse CD11b eBioscience PE-Cyanine 7 Clone M1/70, Invitrogen, 25-0112-82) to specifically identify myeloid cells, Ly-6G (AF700 rat anti-mouse Ly-6G Clone 1A8, BD Pharmingen, 561236) to exclude granulocytes, and Ly-6C (anti-M0 Ly6C eBioscience PE Clone HK1.4, Invitrogen, 12-5932-82) to exclude infiltrating inflammatory monocytes. All the antibodies were used at a final dilution of 1:200. A total of 10,000 cells were quantified using a FACSLyric flow cytometer. Analysis was performed using FlowJo™(10.10.0) software. Primary readouts included frequencies of MX04+ cells within microglia/monocytes (CD45+/CD11b+Ly-6G-) and absolute cell numbers of MX04+ cells, total myeloid cell numbers and MX04 mean fluorescence intensity (MFI) of MX04+ cells. Initial gating on FSC-A versus SSC-A was used to exclude debris, selecting for a relatively homogenous cell population. To avoid spectral overlap and potential interference with the vital MX04 emission signal, an exogenous viability dye was omitted. Total myeloid cells were subsequently identified as double-positive for CD45 (FITC) and CD11b (PE-Cy7). While samples were stained with Ly-6G (Alexa 700) and Ly-6C (PE) to exclude granulocytes and infiltrating monocytes, no distinct Ly-6G or Ly-6Cpopulations were detected in these homogenous preparations, and therefore explicit exclusion gates for these markers were not applied in the final analysis. MX04+ cells were then gated from the parent CD45+/CD11b+ myeloid population. Notably, a hyper-fluorescent (MX04^high^) subpopulation was observed. Because anomalously high, non-specific fluorescence is a well-established artifact of compromised membrane integrity in dead or dying cells, this MX04^high^ population was conservatively excluded from the final analytical gate. This ensured that the quantification strictly reflected specific, physiological amyloid phagocytosis within the true MX04+ intact microglial population. Gating strategy represented in Extended Data Fig. 1d.

#### Statistical analysis

Dose-response study (Fig. 1f). MX04⁺ myeloid-cell mean fluorescence intensity (MFI) values were log₂-transformed before analysis. Antibody effects were assessed using a linear model with dosing group, experimenter and experimental day as predictors. The antibody effect was modeled as a categorical variable with four levels (control, 7, 20 and 60 mg kg⁻¹). Experimenter and experimental day were included as predefined design covariates because the experiment was conducted across two days by two experimenters; dosing groups were balanced across these factors. Each dose was compared with the control group using Dunnett-adjusted contrasts from the fitted model, controlling the family-wise error rate across the three planned comparisons. For visualization, covariate-adjusted values were obtained by subtracting the estimated experimenter and experimental-day effects while retaining the overall mean and were back-transformed to the original scale.

Time-course study (Fig. 1g). Mouse-level percentages of MX04⁺ myeloid cells were compared between TREM2/Aβ antibody and comparator groups separately at 7, 14 and 21 d using two-sided Wilcoxon rank-sum tests. The resulting three P values were adjusted for multiple comparisons using Holm’s procedure. Experimental day coincided with time point and was therefore not included as an independent covariate. Administration allocation was not confounded with experimenters, and exploratory analyses showed no evidence of an experimenter effect on the analyzed outcomes; no additional covariate adjustment was applied.

### Chronic prophylactic dosing paradigm

#### Antibody administration and tissue collection

To evaluate the long-term effects of chronic dosing, female APPswePS2 transgenic mice received biweekly intraperitoneal (i.p.) injections for 4 months (total of 9 injections) starting at 3 months of age. Experimental groups included an untreated control cohort (harvested at 7 months of age), a baseline control cohort (harvested at 3 months of age prior to dosing) and test group receiving TREM2/A*β* bispecific antibody at 20 mg/kg per injection. Animals were sacrificed 14 days following the final dose at 7 months of age. Mice were deeply anesthetized with pentobarbital i.p. (100 mg/kg, i.p.; Streuli Pharma) and transcardially perfused with PBS. The brains were then harvested and halved longitudinally. One hemisphere was snap-frozen on dry ice for cryosectioning and staining and the other was formalin-fixed and paraffin-embedded. Sectioning on fresh frozen hemisphere was performed using a cryostat. Sections were cut at 10 µm thickness. Three consecutive sections were mounted on the same slide and stained.

#### Staining and image acquisition

One slide containing three consecutive sections per slide was stained and one slide was used as autofluorescence control. Frozen sections were thawed at room temperature for 15 minutes, followed by fixation in 4% PFA in PBS for 15 minutes as described in the previous section (Staining and Image acquisition section of Plaque Decoration experiment). Slides were blocked for 30 minutes at RT in PBS containing 1% BSA, 1% OVA, 1% NGS, 0.3% Triton X-100, and 0.01% Tween-20. Sections were subsequently incubated for 1 hour at RT with AF647-conjugated anti-*β*-amyloid antibody (MOAB-2 AF647, NOVUS cat. no. NBP-13075AF647) in blocking buffer at 6.25 µg/ml. Staining proceeded as previously indicated above Staining and Image acquisition section of Plaque Decoration experiment). Amyloid plaque burden was quantified as the percentage of MOAB-2 positive area within the region of interest (ROI) in the thalamus, hippocampus and cortex. Three brain sections were quantified per mouse, and section-level measurements were averaged within each brain region to obtain a single value per mouse. Mouse-level sample sizes were n = 8 per group for thalamus and cortex and n = 7 per group for hippocampus. Study groups were compared separately within each brain region using two-sided Wilcoxon rank-sum tests. P values were adjusted across the three regional comparisons using Holm’s step-down procedure to control the family-wise error rate.

### Acute in vivo study for spatial transcriptomics analysis

#### Antibody administration and tissue collection

In an acute paradigm, 8 months old females APPswePS2 mice were injected with 60 mg/kg of either a DP47 non-targeting Fc-silent antibody or TREM2/Aβ bispecific antibody 24 hours prior termination. Mice were deeply anesthetized with pentobarbital i.p. (100 mg/kg, i.p.; Streuli Pharma) and transcardially perfused with PBS. The brains were then harvested and halved longitudinally. One hemisphere was snap-frozen on dry ice for cryosectioning and the other was formalin-fixed and paraffin-embedded followed by ST.

#### Human antibody and amyloid-β immunofluorescent staining

Formalin-fixed, paraffin-embedded mouse brain tissues were sectioned at 5 µm, mounted on Superfrost Plus slides (Epredia, cat. no. J1800AMNZ) and baked at 60 °C for 1 h. Sequential duplex IF staining was performed on a Ventana DISCOVERY Ultra automated platform (Roche Diagnostics). Slides were deparaffinized on the instrument for 34 min at 69 °C, followed by antigen retrieval in Cell Conditioning 2 (CC2) buffer for 40 min at 100 °C.

Endogenous peroxidase activity and nonspecific binding were blocked using DISCOVERY Inhibitor and DISCOVERY Antibody Block, respectively, for 16 min each. Tissue-bound human antibodies, including the TREM2/Aβ bispecific antibody, were detected using a biotinylated goat anti-human IgG F(ab′)2 antibody (LifeSpan BioSciences, cat. no. LS-C61384; 1:50) diluted in Antibody Diluent (Abcam, cat. no. ab64211) and incubated for 6 h without heating. Detection was performed using DISCOVERY OmniMap anti-Goat HRP for 32 min, followed by fluorescent signal development with the DISCOVERY FAM Kit (Roche Diagnostics) for 60 min.

Amyloid-β was subsequently detected using Alexa Fluor 647-conjugated mouse monoclonal MOAB-2 antibody (Novus Biologicals, cat. no. NBP2-13075AF647; 1:500) diluted in Ventana antibody diluent in DISCOVERY Antibody Diluent (Ventana, cat. no. 760-108) and incubated for 60 min at 37 °C. Slides were counterstained with DAPI for 12 min, coverslipped with ProLong Glass Antifade Mountant (Thermo Fisher Scientific, cat. no. P36980) and imaged using a Zeiss Axio Scan.Z1 slide scanner.

### Visium spatial transcriptomics and data analysis

#### Tissue processing and library preparation

In all Visium experiments, sample RNA quality was confirmed according to the 10x Genomics Tissue Preparation Guide. Four sections of 5μm FFPE are trimmed from excess paraffin and placed in pre-chilled 2 ml low binding tubes for RNA extraction with Qiagen RNeasy FFPE kit. FFPE blocks were sectioned with 5 μm thickness, on a VWR SuperFrost Plus slide and dried for 3 hours in an oven at 42°C. They were subsequently incubated overnight at room temperature in a desiccator. Untreated and treated samples originated from separate mouse studies and were processed in separate experimental batches. Untreated samples were embedded in a coronal orientation, whereas treated samples were embedded in a sagittal orientation. Minor protocol differences between conditions are detailed below, with values for treated samples listed first, followed by untreated samples in parentheses.

Samples were processed according to the Visium CytAssist protocol for FFPE – Deparaffinization, Decrosslinking, IF Staining & Imaging protocol (CG000519, Rev E). IF staining was performed using a direct fluorophore-conjugated antibody approach, omitting the optional TrueBlack quenching step. Sections were incubated with a mouse anti-amyloid-β antibody conjugated to Alexa Fluor 647 (1:200; Novus Biologicals, cat. no. NBP2-13075AF647). After coverslipping, slides were imaged at ×20 magnification using a Zeiss Axio Scan.Z1 slide scanner to detect nuclear fluorescence (λ = 463 nm) and amyloid-β fluorescence (λ = 647 nm).

Samples were immediately processed via the Visium Cytassist protocol (CG000495, Rev E/Rev D). Prepared libraries were sequenced with a NovaSeq6000 targeting a sequencing depth of 45,000 (25,000) reads per spot. Automatic tissue detection and image registration was performed via Loupe browser (v8.0.0). Image alignment outputs and raw sequencing data were co-processed using 10x Genomics Space Ranger (v2.0.1) aligned against the *Mus musculus* reference genome (mm10-2020-A). Downstream ST analyses were conducted in Python using packages from the scverse ecosystem, including Scanpy, Squidpy, and SpatialData.^81–83^

#### Amyloid plaque segmentation and Visium integration

Amyloid plaques were detected on whole-slide images using a custom pixel classifier in QuPath (v. 0.4). The classifier operated at a spatial resolution of 1.816 µm/pixel, using Gaussian-smoothed (σ = 1.0) Cy5 and DAPI channel intensities as input features. A two-class artificial neural network multilayer perceptron (ANN-MLP; sigmoid activation, trained with resilient backpropagation) classified pixels as either “Plaque” or background. Visium spot coordinates were aligned to Cytassist images using a modified community QuPath script, incorporating a 1.25x spot diameter scaling factor to account for plaques in the immediate vicinity of each Visium spot. To extract Visium spot level plaque measurements, the Warpy pipeline was used to co-register the Cytassist images (and spot positions) with the IF images containing the segmented plaques.^84^ Following co-registration, spot coordinates were projected onto the IF channels to quantify the total plaque area associated with each Visium spot.

#### Quality control - untreated cohort

Quality control was performed on a per-sample basis using Scanpy (v1.11.0). Sample-adaptive filtering thresholds were applied for the four untreated samples: for the high unique molecular identifiers (UMIs) count sample (Extended Data Fig. 2a), spots with fewer than 1,000 or more than 120,000 total counts were removed; for the remaining three samples, thresholds of 500 and 60,000 total counts were used. Genes detected in fewer than 5 spots were excluded. After filtering, 7,303 spots across 4 samples were retained for downstream analysis.

#### Normalization, clustering and annotation - untreated cohort

Filtered count matrices were concatenated, and raw counts were retained in a separate layer for pseudobulk analysis. Counts were total-count normalized to the median library size and log1p-transformed. Highly variable genes (HVGs) were identified independently across libraries using the Seurat v3 method (2,500 genes per library), and genes identified as highly variable in at least one library were retained, yielding 4,527 HVGs. Expression values were scaled to zero mean and unit variance. Principal component analysis (PCA) was computed on the scaled HVG matrix (50 components). Batch effects across the four samples were corrected using Harmony.^85^ A k-nearest-neighbor graph (n_neighbors = 15) was constructed on the Harmony-corrected PCA space, followed by two-dimensional embedding and visualization using Uniform Manifold Approximation and Projection (UMAP). Unsupervised graph-based clustering was performed using the Leiden algorithm (resolution = 0.6), yielding 26 distinct clusters. Clusters were manually assigned to anatomical structures by matching their spatial distribution to histological landmarks and annotated regions in the Allen Mouse Brain Atlas.^86^ Anatomical assignments were further supported by concordant expression of established region-specific markers, including *Fibcd1* for hippocampal CA1,^87^ *Penk* for striatum,^88^ *Tcf7l2* for thalamus,^89^ and *Mbp* for fiber tracts and oligodendrocytes (Extended Data Fig. 2c).^90^ The 26 clusters were consolidated into 10 anatomical regions: cortex, hippocampus, thalamus, fiber tracts, midbrain, hypothalamus, cerebral nuclei, olfactory area, meninges and pontine gray (Extended Data Fig. 2c-d).

#### Plaque integration and effect - untreated cohort

Amyloid plaque burden was quantified by IF imaging of the same tissue sections used for Visium profiling. Plaque area per spot (μm²) was obtained from segmented IF images and mapped to Visium coordinates by aligning the imaging grid with the Visium array geometry. Pearson correlations were calculated between normalized gene expression and plaque area to identify plaque-associated genes.

For differential expression analyses, spots were restricted to cortex, hippocampus, thalamus and fiber tracts (n = 4,634). Spots were stratified into four plaque-burden groups (Extended Data Fig. 2e), with plaque-positive spots divided into tertiles: no plaque (0 μm²), low (0–108.83 μm²), medium (108.83–484.78 μm²) and high (>484.78 μm²). Differences in plaque-category distributions among brain regions were assessed using a chi-squared test of independence, followed by Bonferroni-corrected pairwise comparisons. Brain region was included as a covariate in the DESeq2 pseudobulk model to account for regional variation in plaque burden.

Spot-level raw counts were aggregated into pseudobulk profiles by sample, plaque category and brain region. Differential expression was assessed using PyDESeq2 with brain region, sample identity and plaque area of each pseudobulk profile as covariates. Plaque-associated expression changes were estimated by comparing the fitted expression at the maximum observed mean plaque area with that at zero plaque area. Statistical significance was defined as a Benjamini–Hochberg-adjusted *P* < 0.05, and genes with |log₂ fold change| > 1 were prioritized for downstream interpretation.

Plaque-induced genes (PIGs) were identified using a robustness-filtering procedure. The 70 genes with the largest positive DESeq2 Wald statistics in the full dataset were used as an initial candidate set. The complete DESeq2 analysis was then repeated 20 times at each of four spot-dropout fractions (5%, 10%, 15% and 20%; 80 iterations total), with spot removal stratified by sample. Candidate genes appearing among the top 70 genes in at least 90% of subsampling iterations were retained, yielding a 56-gene robustness-filtered PIG signature (Extended Data Fig. 2f). This procedure prioritized genes whose plaque-associated signal was stable to moderate variation in spot composition. The resulting PIG set was compared with published PIG sets from Chen et al.^49^ (57 genes) and Miyoshi et al.^48^ (63 genes) (Fig. 2g). Pairwise overlap significance was assessed using one-sided hypergeometric tests with the 4,527 HVGs as the background gene set.

Gene set enrichment analysis (GSEA) was performed using the preranked implementation in GSEApy, with genes ranked by the DESeq2 Wald statistic. Enrichment was tested against Gene Ontology Biological Process 2023 gene sets, restricting gene sets to 10–500 genes and using 10,000 permutations (Extended Data Fig. 2g).

To reduce redundancy among GO terms meeting an FDR < 0.25 threshold, pathways were grouped based on overlap of their leading-edge genes. Pairwise Jaccard similarities were calculated between leading-edge gene sets separately for positively and negatively enriched pathways, and a weighted graph was constructed by connecting pathway pairs with Jaccard similarity ≥ 0.20. Functional groups were identified using Louvain community detection and summarized descriptively by the median normalized enrichment score (NES), minimum pathway-level FDR and fraction of constituent pathways with FDR < 0.05. Functional groups were manually annotated based on their constituent pathways and recurrent leading-edge genes, with LLM-assisted interpretation used to support label assignment (Fig. 2h and Supplementary Table 2).

#### Quality control - TREM2/Aβ antibody cohort

Spatial gene-expression data from sagittal brain sections of 8-month-old APPswe–PS2 mice treated with the bispecific TREM2/Aβ antibody (n=8) or an inert control antibody (n=7) were processed separately for each sample. Spots affected by tissue-edge artefacts or containing fewer than 1,000 UMIs were excluded. An upper UMI threshold corresponding to the 99.5th percentile across the cohort (65,584 UMIs) was applied, with the threshold increased to 90,000 UMIs for selected samples with higher count distributions to retain bona fide high-density regions, including the dentate gyrus (Extended Data Fig. 3a). Genes detected in fewer than five spots were excluded from downstream analyses.

#### Normalization, clustering and annotation - TREM2/Aβ antibody cohort

Filtered samples were concatenated and normalized using standard Scanpy workflows: raw counts were stored in a separate layer for downstream pseudobulk analysis, total counts were normalized per spot, and data were log-transformed. Highly variable genes (HVGs) were identified within libraries using the dispersion-based Seurat method (2,500 genes per library), and genes identified as highly variable in at least one library were retained. HVG expression was subsequently scaled to zero mean and unit variance. PCA was performed retaining 50 components, followed by nearest-neighbor graph construction, UMAP visualization and Leiden clustering (resolution = 0.4). The resulting 14 clusters were manually assigned to nine anatomical regions based primarily on spatial location: cortex (inner and outer layers), hippocampus, thalamus, fiber tracts, cerebral nuclei (striatum and pallidum), midbrain, olfactory area, ventricle (choroid plexus + ventricle associated spot layer) and hypothalamus (Fig. 3b,c).

#### Pseudobulk differential expression analysis - TREM2/Aβ antibody cohort

To evaluate comparability of TREM2/Aβ antibody and control groups, two complementary analyses were performed on the full dataset. First, per-mouse region proportion vectors from cluster-based annotations were compared using an exact permutation test. The total variation distance (TVD) between group-mean proportion vectors served as the test statistic, with compound labels permuted across all 15 mice. Second, local dosing-group mixing in transcriptomic space was assessed using kBET (k-nearest-neighbor Batch Effect Test)^91^ as implemented in scib-metrics v0.6.0. For each spot, the treatment composition of its 50 nearest neighbors in PCA space was compared to the global composition via a chi-squared test (α = 0.05). To distinguish treatment-associated segregation from inter-individual variation, the observed kBET acceptance rate was compared with a mouse-level permutation null distribution generated from 100 permutations of treatment labels across mice while preserving within-mouse spot structure.

Analyses were restricted to regions with substantial plaque burden: cortex, hippocampus, fiber tracts, olfactory area and thalamus. Raw counts were aggregated into pseudobulk profiles for each combination of mouse, plaque-burden category and brain region, thereby retaining regional and plaque-associated transcriptional heterogeneity within individual animals. Differential expression was assessed using PyDESeq2 v0.5.0. The combined-region model included mean plaque area, brain region and treatment condition as covariates, with treatment effects estimated by comparing treated and control groups. Per-region models were fitted separately with mean plaque area and treatment condition as covariates. Genes with Benjamini–Hochberg-adjusted *P* < 0.05 and |log₂ fold change| > 0.5 were considered differentially expressed (Fig. 3d, Extended Data Fig. 3e and Supplementary Table 3).

Gene set enrichment analysis was performed using GSEApy v1.1.8 and Gene Ontology Biological Process 2023 gene sets. For preranked GSEA, genes were ranked by the PyDESeq2 Wald statistic from the treated-versus-control contrast, using 1,000 permutations and restricting gene sets to 5–1,000 genes. Enrichment analyses were performed for the combined-region contrast and separately for each plaque-affected brain region (Extended Data Fig. 3d and Supplementary Table 3).

#### Cell type deconvolution - TREM2/Aβ antibody cohort

Cell-type composition of Visium spots was estimated using cell2location v0.1.4 with a single-cell RNA-seq reference from PS2APP mice.^65^ Reference genes were filtered based on detection frequency and non-zero expression (cell_count_cutoff = 5, cell_percentage_cutoff2 = 0.03, nonz_mean_cutoff = 1.12), followed by selection of 4,000 highly variable genes using the Seurat v3 method while accounting for sample identity. Cell-type reference signatures were estimated using negative-binomial regression with sample identity as a batch covariate and trained for 650 epochs.

Reference signatures were mapped to shared non-mitochondrial genes in the Visium dataset, and the spatial cell2location model was trained for 30,000 epochs using an expected abundance of 30 cells per spot and detection_alpha = 20. Cell-type abundance was represented by the 5th percentile of the posterior distribution (q05_cell_abundance_w_sf) as a conservative abundance estimate (Fig. 3e and Extended Data Fig. 4). For each cell type and region, predicted abundance was summarized as the median across spots within each mouse. Treated and control mice were compared using two-sided Mann–Whitney U tests, with Benjamini–Hochberg correction across cell type–region comparisons.

#### Upregulated gene signature scoring and effect size analysis

An independently derived 51-gene signature comprising genes upregulated in the VisiumHD treated-versus-control comparison (adjusted *P* < 0.05, log₂ fold change > 1) was scored across Visium spots using Scanpy score_genes (ctrl_size = 50, n_bins = 25, use_raw = True). TREM2/Aβ antibody effects were evaluated using the mouse as the experimental unit (n = 8 treated, n = 7 control). For each mouse, mean signature scores were calculated across all spots and separately across plaque-positive spots (plaque area > 0). Effect sizes were quantified using Hedges’ *g* with small-sample correction, and group differences were assessed using two-sided Mann–Whitney U tests.

### Visium HD spatial transcriptomics and data analysis

#### Tissue processing and library preparation

Four samples (two treated and two control) were selected for Visium HD profiling based on quality metrics from the preceding Visium experiment (Extended Data Fig. 3a). FFPE blocks were sectioned using the same parameters as for conventional Visium profiling, and IF staining was performed using the same antibody concentrations. Tissue processing followed the Visium HD FFPE Tissue Preparation Handbook (Rev B, November 2024) and CytAssist Spatial Gene Expression Reagent Kits for FFPE protocol (CG000685, Rev B). Libraries were sequenced on a NovaSeq 6000 to a mean depth of ≥1,000 reads per 8-µm bin. Tissue detection and image registration were performed in Loupe Browser v8.0.0, and sequencing data were processed with Space Ranger v3.1.2 using the *Mus musculus* mm10-2020-A reference. Downstream analyses were performed in Python using Scanpy, Squidpy and SpatialData.^81–83^

#### Amyloid plaque segmentation and aggregation

Amyloid plaques were segmented from the red channel of full-resolution Visium HD IF images using a parallelized random-walker algorithm implemented in scikit-image, with intensity thresholds derived from Otsu’s method. Connected components smaller than 100 pixels were removed, and plaque masks were expanded outward by 15 µm to capture the peri-plaque microenvironment, with expansion constrained to prevent overlap between neighboring plaque domains. Resulting plaque polygons were stored in SpatialData for downstream spatial analyses. Raw gene-expression counts from 2-µm Visium HD bins within each expanded plaque domain were aggregated per plaque using sopa.^92^ Plaques with fewer than 500 total counts and genes detected in fewer than five plaques were excluded from downstream analyses.

#### Preprocessing and niche differentiation

Plaque-level expression profiles were total-count normalized and log-transformed. Highly variable genes (HVGs) were identified within samples using the dispersion-based Seurat method (2,500 genes per sample), and genes identified as highly variable in at least one sample were retained. HVG expression was scaled to zero mean and unit variance, and PCA was performed retaining 50 components. A k-nearest-neighbor graph (15 neighbors) was constructed in PCA space, followed by UMAP visualization and Leiden clustering (resolution = 0.3) to identify transcriptionally distinct plaque niches (Fig. 4b,c). Niche-associated genes were identified using Wilcoxon rank-sum tests on log-normalized, unscaled expression values (Extended Data Fig. 5c).

Differences in plaque area among transcriptomically defined niches were assessed using linear mixed-effects models with log-transformed plaque area as the outcome, plaque niche as a fixed effect and mouse identity as a random intercept. Pairwise model-derived contrasts were adjusted using the Holm method, and effect sizes were reported as ratios of geometric mean plaque areas with 95% confidence intervals. Analyses were performed using statsmodels v0.14.4.

For niche-specific differential expression analysis, raw counts were aggregated within each sample and plaque niche. To reduce sensitivity to individual plaques, plaques within each sample–niche combination were randomly partitioned into five subsets and counts were summed within each subset. Differential expression was assessed using PyDESeq2 with mean plaque area included as a covariate, comparing treated and control samples within each plaque niche. Genes with Benjamini–Hochberg-adjusted *P* < 0.05 and |log₂ fold change| > 1 were considered differentially expressed (Fig. 4f, Extended Data Fig. 5f and Supplementary Table 4). An equivalent analysis was performed on plaque niches identified after Harmony correction for regional effects (Extended Data Fig. 5j and Supplementary Table 4).

Gene set enrichment analysis was performed using GSEApy. Within each plaque niche, genes were ranked by the PyDESeq2 Wald statistic from the treated-versus-control contrast and analyzed using preranked GSEA against Gene Ontology Biological Process 2023 gene sets (Fig. 4g and Supplementary Table 4). Redundant GO terms were consolidated into functional pathway groups using the leading-edge gene overlap procedure described above, with separate clustering of positively and negatively enriched terms (FDR < 0.25). Groups were summarized by the median normalized enrichment score (NES) and the fraction of constituent pathways with FDR < 0.05 (Fig. 4g).

#### Plaque niche deconvolution

Cell-type composition of plaque-level transcriptomes was estimated using cell2location with a 200,000-cell subset of the Allen Brain Cell Atlas as reference.^66^ Cell-type annotations were consolidated into broad inhibitory, excitatory, hippocampal and non-neuronal populations, including oligodendrocytes, astrocytes, vascular cells and microglia/perivascular macrophages. Reference genes were filtered based on detection frequency and non-zero expression (cell_count_cutoff = 5, cell_percentage_cutoff = 0.03, nonz_mean_cutoff = 1.12). Cell-type reference signatures were estimated using negative-binomial regression with sample identity as a batch covariate and sequencing platform as an additional categorical covariate, and trained for 400 epochs. Mitochondrial genes were excluded before spatial mapping. The cell2location spatial model was trained for 30,000 epochs with sample identity as a batch covariate, an expected abundance of 30 cells per plaque domain (N_cells_per_location = 30) and detection_alpha = 20. Posterior cell-type abundance estimates were used for downstream analyses (Fig. 4e and Extended Data Fig. 5d,f).

Differences in estimated microglial abundance among plaque niches were assessed using mixed-effects models with log-transformed cell2location abundance estimates (q05 posterior) as the outcome. To determine whether niche-associated differences were independent of plaque size, a second model additionally included log-transformed plaque area as a fixed-effect covariate. Overall niche effects were assessed by likelihood-ratio tests comparing full and reduced models fitted by maximum likelihood. Pairwise contrasts were Holm-adjusted, with effect sizes reported as ratios of geometric mean abundances and 95% confidence intervals. Analyses were performed using statsmodels v0.14.4.

#### Plaque morphology analysis

For each plaque, we calculated area, circularity (4π × area/perimeter², using a Crofton-estimated perimeter and capping values at 1), aspect ratio (major/minor axis length of the ellipse with equivalent second moments) and solidity (area/convex-hull area) using scikit-image (v0.25.2). Plaques smaller than 300 pixels (approximately 62 µm²) were excluded because pixelation compromises the reliability of shape descriptors at this size.

Each morphological metric was analyzed using a linear mixed-effects model with plaque niche as a fixed effect and mouse as a random intercept to account for within-mouse dependence (statsmodels v0.14.4). Area and aspect ratio were log-transformed, whereas circularity and solidity were logit-transformed after clipping values to the interval 0.005–0.995. The overall effect of plaque niche was assessed using likelihood-ratio tests of maximum-likelihood fits, with Benjamini–Hochberg correction across the four metrics. All 15 pairwise niche contrasts were evaluated using two-sided Wald z-tests on restricted maximum-likelihood fits, with Holm correction applied within each metric. Effect sizes are reported as geometric-mean ratios for area and aspect ratio, and odds ratios on the logit scale for circularity and solidity, with 95% confidence intervals. Full statistical results are provided in Supplementary Table 4.

#### Domain detection used for plaque niche differentiation

Spatial domains were identified using BANKSY^93^ on 16-µm-binned Visium HD data jointly across the four samples. Following total-count normalization and selection of 2,000 highly variable genes, BANKSY representations were computed using 30 geometric nearest neighbors, uniform neighbor weighting, maximum azimuthal order m=1 and spatial weight λ=0.8. PCA was performed retaining 50 components, followed by nearest-neighbor graph construction (50 neighbors), UMAP visualization and Leiden clustering. A resolution of 0.25 was used for downstream annotation. Spatial coordinates were offset between samples during joint processing to prevent cross-sample neighbor assignment.

BANKSY domains were manually annotated as cortex layers 1 and 2–6, hippocampus, thalamus, midbrain/hypothalamus, fiber tracts or ventricles; ambiguous domains were excluded. Spatial domain boundaries were converted to polygons and transferred to plaque-level SpatialData objects by spatial intersection. Plaques intersecting more than one anatomical region were excluded to retain region-specific assignments.

As a sensitivity analysis to account for anatomical region-associated variation in plaque microenvironment composition, plaque-level expression profiles were re-clustered after Harmony correction using BANKSY-derived anatomical region labels as the integration variable. Highly variable genes (HVGs; n = 2,500) were selected using the dispersion-based Seurat method while accounting for BANKSY region. HVG expression was scaled to zero mean and unit variance with values clipped at 10, and PCA was performed retaining 50 components. Harmony integration was then applied using BANKSY region labels, followed by nearest-neighbor graph construction (15 neighbors), UMAP visualization and Leiden clustering (resolution = 0.3; Extended Data Fig. 5i,j). Differential expression between Harmony-corrected clusters was assessed using the Wilcoxon rank-sum test on log-normalized raw expression values. Cluster-associated genes were identified using Wilcoxon rank-sum tests on log-normalized, unscaled expression values. The abundance of the interferon-associated plaque niche was quantified as its proportion of plaques within each sample and compared between study groups (Extended Data Fig. 5k).

#### Interferon-responsive signature enrichment and spatial co-localization

TREM2/Aβ antibody-upregulated genes (DESeq2-adjusted P ≤ 0.05 and log2 fold change > 1) were compared with published 50-gene signatures of interferon-responsive astrocytes (IRA), oligodendrocytes (IRO) and microglia (IRM)^13,14^. For each signature, only genes represented among the 13,301 genes retained and tested in the VisiumHD pseudobulk differential-expression analysis were considered. Enrichment was assessed separately for each signature using one-sided hypergeometric tests, with the 13,301 tested genes used as the background gene universe. P values from the three signature-enrichment tests were adjusted for multiple comparisons using the Holm method. Fold enrichment was calculated as the ratio of the observed overlap to that expected under random sampling from the background gene universe.

To assess spatial co-localization of the TREM2/Aβ antibody-response signature with interferon-responsive glial programs and predicted T cell abundance, we calculated Lee’s *L* bivariate spatial association statistic independently for each Visium sample (n = 15). For each sample, a spatial-neighbor graph was constructed by Delaunay triangulation of spot coordinates, and edges exceeding 1.5 times the median edge length were removed to prevent connections across tissue gaps. The resulting spatial weights matrix was row-standardized. Four comparisons were evaluated per sample: the TREM2/Aβ antibody-response signature score versus the IRA, IRO and IRM signature scores, calculated using scanpy.tl.score_genes, and versus cell2location-predicted T cell abundance. Significance was assessed using 9,999 permutations, with Monte Carlo *P* values calculated using the +1 correction. *P* values were adjusted for the four within-sample comparisons using the Holm method. Because the 51-gene TREM2/Aβ antibody-response signature shared 23, 18 and 36 genes with the IRA, IRO and IRM signatures, respectively, we performed a sensitivity analysis in which shared genes were removed from each published signature, signature scores were recalculated and Lee’s *L* was recomputed. No overlap-exclusion analysis was required for predicted T cell abundance, which was derived independently by cell2location deconvolution.

### Xenium spatial transcriptomics and data analysis

#### Panel design

The Xenium Mouse Brain panel (247 genes) was supplemented with 100 custom targets (Supplementary Table 5). Custom genes were selected to capture microglial states described in previous single-cell studies,^4,94^ including interferon-responsive, disease-associated microglia (DAM), TREM2-dependent and TREM2-independent states, and proliferating microglia. Genes identified as TREM2/Aβ antibody-upregulated in the Visium analysis, including *Cxcl10*, *Ccl12* and *Ifit3*, were also included.

#### Sample preparation

Six samples were selected for Xenium profiling, including the four samples used for Visium HD and two additional samples selected based on quality metrics from the preceding Visium experiment (Extended Data Fig. 3a). FFPE tissue was prepared according to the Xenium In Situ FFPE Tissue Preparation Handbook (CG000578, Rev E). Sections (5 µm) were mounted directly onto Xenium slides, incubated at 42 °C for 3 h and desiccated overnight at room temperature. Samples were distributed across two Xenium slides with alternating treated and control samples to minimize slide-associated confounding. Xenium processing was performed at 10x Genomics (Pleasanton, CA). One control sample (C20) exhibited extensive tissue tearing affecting the regions of interest and was excluded from downstream analyses, resulting in a final cohort of five samples (n = 3 treated, n = 2 control). Downstream analyses were performed in Python using Scanpy, Squidpy and SpatialData.^81–83^

#### Segmentation and preprocessing

Xenium outputs were imported into SpatialData objects and stored in Zarr format. Cell segmentation was refined using Proseg,^95^ and resegmented samples were concatenated and processed following the workflow of Marco Salas et al.^96^ Cells with fewer than 40 total transcripts or fewer than 15 detected genes were excluded. Counts were normalized to 100 transcripts per cell, log-transformed and scaled. PCA was performed retaining 50 components, followed by construction of a k-nearest-neighbor graph (k = 16). Louvain clustering was evaluated at resolutions 0.2, 0.5 and 1.1, with resolution 1.1 used for downstream cell-type annotation.

#### Cell type annotation

Cell types were annotated using marker-gene scoring. Curated marker sets for 27 cell-type categories were scored per cell using Scanpy score_genes, Z-normalized across cells and averaged within Louvain clusters (resolution = 1.1). Clusters were assigned using a custom hierarchical classifier incorporating marker-score magnitude, separation between the two highest-scoring candidate cell types and predefined lineage relationships to resolve ambiguous assignments, including excitatory neuronal subtypes and oligodendrocyte-lineage populations.

Major cell populations, including microglia, astrocytes, oligodendrocytes and endothelial cells, were subclustered using Leiden clustering (resolution = 0.25–0.4). Cluster-associated genes were identified using Wilcoxon rank-sum tests, and established markers were used for annotation. Interferon-responsive glial states were identified using published gene signatures for interferon-responsive microglia and oligodendrocytes and astrocytes.^14,68^ The union of these signatures comprised 16 genes represented in the Xenium panel, and the same gene set was applied to all three parent cell types. Interferon scores were calculated using Scanpy score_genes on log-normalized counts (target sum = 10,000), as the mean expression of the 16 signature genes minus the mean expression of expression-matched control genes. Scores were converted to robust z-scores using the median and median absolute deviation (MAD) calculated separately for each parent cell type, pooling cells across all five samples. Cells with robust z-scores >3 were classified as interferon-responsive microglia (IRM), astrocytes (IRA) or oligodendrocytes (IRO), according to their parent cell type.

Expression of the TREM2/Aβ antibody-response signature across Xenium-defined interferon-responsive states was assessed using genes upregulated in the Visium HD treated-versus-control comparison (adjusted P < 0.05, log₂ fold change > 0.5; 69 genes), of which 14 were included in the Xenium panel. The lower fold-change threshold, compared with the 51-gene signature used for Visium scoring and Lee’s L analysis (log₂ fold change > 1), was chosen to increase gene coverage in the Xenium panel. Genes were classified as state-specific if detected (count > 0) in more than 20% of cells in only one state, or as state-dominant if detected in more than 20% of cells in multiple states but with mean log-normalized expression more than 0.5 units higher in one state than in the next-highest state (Fig. 5f).

### T cell immunofluorescent staining

Formalin-fixed, paraffin-embedded tissues were sectioned at 3.5 µm, mounted on Superfrost Plus slides (Epredia, cat. no. J1800AMNZ) and baked at 60 °C for 30 min. Sequential duplex IF staining was performed on a Ventana DISCOVERY Ultra automated platform (Roche Diagnostics). Slides were deparaffinized with EZ Prep, followed by antigen retrieval in Cell Conditioning 2 (CC2) buffer for 40 min at 100 °C.

Endogenous peroxidase activity and nonspecific binding were blocked using DISCOVERY Inhibitor and DISCOVERY Antibody Block, respectively. Slides were incubated with rabbit polyclonal anti-CD3 antibody (Dako/Agilent, cat. no. A0452; 1:100) for 32 min at room temperature, followed by anti-rabbit HRP detection and tyramide signal amplification with Opal 520 (Quanterix, cat. no. FP1487001KT). Amyloid-β was subsequently detected using Alexa Fluor 647-conjugated Moab-2 antibody (Novus Biologicals, cat. no. NBP2-13075AF647; 1:500) for 60 min at 37 °C. Slides were rinsed, coverslipped with ProLong Glass Antifade Mountant (Thermo Fisher Scientific, cat. no. P36980) and imaged on a PhenoImager HT platform (Quanterix).

### Xenium & CD3 staining integrated analysis

#### T cell segmentation from immunofluorescence imaging

CD3 and Moab-2 IF images were registered to the Xenium coordinate system using the Xenium Explorer v4.1.1 alignment tool, and the resulting affine transformation was applied to the segmented T cell polygons.

CD3-positive objects were identified from the Opal 520 channel using a tiled random-walker algorithm (β = 10) with 512 × 512-pixel tiles and 50-pixel overlap. Pixels with 16-bit fluorescence intensities below 256 were assigned as background seeds, whereas pixels with intensities ≥512 were assigned as foreground seeds. Pixels with intensities of 256–511 remained unlabelled for classification by the random walker. Objects smaller than 50 pixels were removed, and the remaining connected components were converted to polygons. To improve delineation of CD3-positive cell boundaries, the detected polygons were refined by extending their outlines into adjacent CD3-positive pixels. Candidate pixels were required to exceed both 25% of the object’s peak fluorescence above local background and the local background intensity plus three robust standard deviations. Expansion was restricted to a maximum distance of 6 µm and a maximum object area of 150 µm²; object whose refined area would exceed 150 µm² keeps its original outline. After transformation into Xenium coordinates, CD3-positive objects located more than 100 Xenium pixels (21.25 µm) from the nearest tissue-cell boundary were excluded. For each Xenium-segmented cell, the Euclidean distance from its centroid to the boundary of the nearest retained CD3-positive object was calculated using a spatial scale of 0.2125 µm per Xenium pixel, as specified in experiment.xenium. Because registration involved consecutive rather than identical tissue sections, these distances represent approximate spatial relationships.

#### Distance-resolved enrichment profiles

To characterize changes in cell-type composition with distance from CD3-positive T cells, enrichment profiles were calculated in sliding distance windows spanning 0–250 µm (20-µm width, 5-µm step). For each cell type X and distance window centered at distance *d*, centered log-ratio (CLR) scores were calculated as

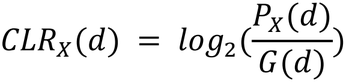

where *P_X_* (*d*) is the proportion of cell type X within the corresponding distance window and *G*(*d*) is the geometric mean proportion across all cell types in that window. Distance-specific enrichment was defined by comparing cells within each window with cells outside that window:

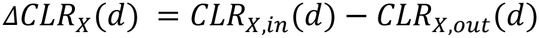

To account for the consistency of spatial association across T cells, each Xenium cell was assigned to its nearest CD3-positive object. Penetrance was defined as the fraction of T cells to which at least one cell of type X was assigned within the corresponding distance window. The final distance-resolved enrichment score was defined as:

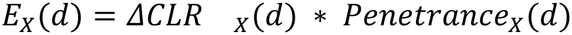

Enrichment profiles were smoothed using Gaussian process regression implemented in scikit-learn v1.8.0, with a kernel comprising a constant amplitude component multiplied by a Matérn kernel (ν = 1.5; initial length scale = 30 µm) and an additive white-noise kernel. Models were fitted with normalize_y=True, and kernel hyperparameters were optimized by maximizing the marginal log-likelihood with three optimizer restarts. Predicted means and pointwise 95% predictive intervals, incorporating the white-noise component, were calculated on a regular distance grid.

A radius of 50 µm was selected from the distance-resolved enrichment profiles of T13 with clear multifocal pattern, and aligns with the <50 µm contact zone previously defined for CD8+ T cell– MHC-II+ myeloid cell interactions in human AD hippocampus.^14^

#### T-cell neighborhood enrichment analysis

Cells were classified as proximal (*Close*) when located within 50 µm of the nearest CD3-positive T-cell boundary and distal (*Far*) when located beyond 50 µm. For each cell type, neighborhood enrichment was calculated as:

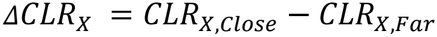

Each cell was assigned to its nearest CD3-positive T cell, and penetrance was defined as the fraction of T cells to which at least one cell of type X was assigned within the 50-µm neighborhood. The final enrichment score was calculated as:

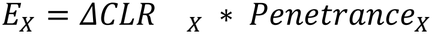

This penetrance correction downweighted cell types whose apparent enrichment was restricted to only a small subset of T cells.

For the pooled T-cell neighborhood analysis, animals were included if at least five interferon-responsive cells (IRM, IRA and IRO combined) were expected within 50 µm of CD3-positive T cells. The expected count was calculated separately for each animal as the number of cells within 50 µm of the nearest T-cell boundary, following tissue filtering, multiplied by the overall fraction of interferon-responsive cells among annotated cells in that animal. The inclusion criterion was applied to the pooled interferon-responsive population, independently of the observed number of proximal interferon-responsive cells or the enrichment scores. Three animals met this criterion (T13, T02 and C06), whereas C09 and T05 were excluded from the pooled analysis.

## Data availability

Raw sequencing data and the Space Ranger and Xenium Onboard Analysis outputs have been deposited in the NCBI Gene Expression Omnibus (GEO) under accession numbers GSE356309 (Visium, untreated APPswe-PS2 mice), GSE356693 (Visium, TREM2/Aβ antibody treatment cohort), GSE356751 (Visium HD) and GSE356645 (Xenium). The GEO records include FASTQ files, filtered count matrices, spatial and image files, immunofluorescence microscope images and, for Xenium, transcript tables, morphology images and cell segmentations. The AnnData and SpatialData objects required to run the analysis code, together with the fully analyzed objects for each dataset, have been deposited on Zenodo (https://doi.org/10.5281/zenodo.24740959).

## Code availability

The code for all analysis used to generate the result presented here are deposited on github: https://github.com/benedekp/Spatial-transcriptomics---TREM2-targeted-therapy.

## Acknowledgements

We thank Dr. I. Knuesel as former drug discovery project leader and co-conceiver of the initial project, Drs. S. Breuer, M. Ebeling, H.P. Grimm, M. Guerard, E. Koller, T. Mueggler, and V. Machado as core members of the preclinical project team, Drs. N. Stokar and F. Romero from the Pathology team, and Drs. G. George, E. Königsberger, S. Offner and J. Büchner from Large Molecule Research at the Roche Innovation Center Munich, Germany, for designing and engineering the bispecific antibodies. We are very grateful to Dr. S. Gutbier, H. Remy, D. Reinhardt, J. Messer, J. Lambotte, A. Kronenberger, L. Goetz, D. Zaugg, D. Klauer, C. Seeger and M. Selhausen for various technical support of the drug discovery project at the Roche Innovation Center Basel, Switzerland. We thank M. Ebeling for the initial Xenium panel design. We thank Drs. G. Di Paolo, L. Collin, and J. Hoozemans for critical feedback on the manuscript. Scientific schematics were generated using Adobe Illustrator, with selected graphical elements adapted from BioRender.com (https://BioRender.com/f3qk0o9).

## Contributions

M.B. led the drug discovery project, designed and oversaw the animal treatment paradigms and their overall analytics, and initiated the collaboration for spatial transcriptomics analysis. J.N. designed the bispecific antibodies, L.T., C.S. performed and analyzed cellular assays, E.M. and M.B. coordinated, oversaw, and co-analyzed cellular and in vivo work and E.M. previously led the drug discovery project. K.H., N.K. and A.V. planned and oversaw the spatial transcriptomics component of the study. B.P. performed the Visium experiments and associated staining, and conducted the downstream spatial transcriptomics analyses. B.P., K.H., N.K. and A.V. designed the follow-up high-resolution spatial profiling and T cell validation strategy. N.G. and M.R. performed the Visium HD experiments, and B.P. performed the Visium HD analyses. B.P. and N.K. designed the Xenium experiment; M.R. performed Xenium sample preparation; and B.P. analyzed and integrated the Xenium and CD3/Aβ immunostaining data. S.K. performed CD3/Aβ immunostaining. S.B. co-designed all animal studies and performed respective power calculations and statistical analyses. R.L., V.D., and A.G. performed in vivo experiments, collected and processed brain tissue, performed and analyzed flow cytometry and immunostaining. A.V., K.H., A.A., N.K., M.S., and S.R. supervised B.P. throughout the spatial omics study. B.P. wrote the original manuscript draft, with input from R.L. on the in vivo studies. A.V., M.B., K.H., A.A., M.S. and S.R. reviewed and substantively revised the manuscript. All authors reviewed and approved the final manuscript.

---

**Extended Data Fig. 1:**
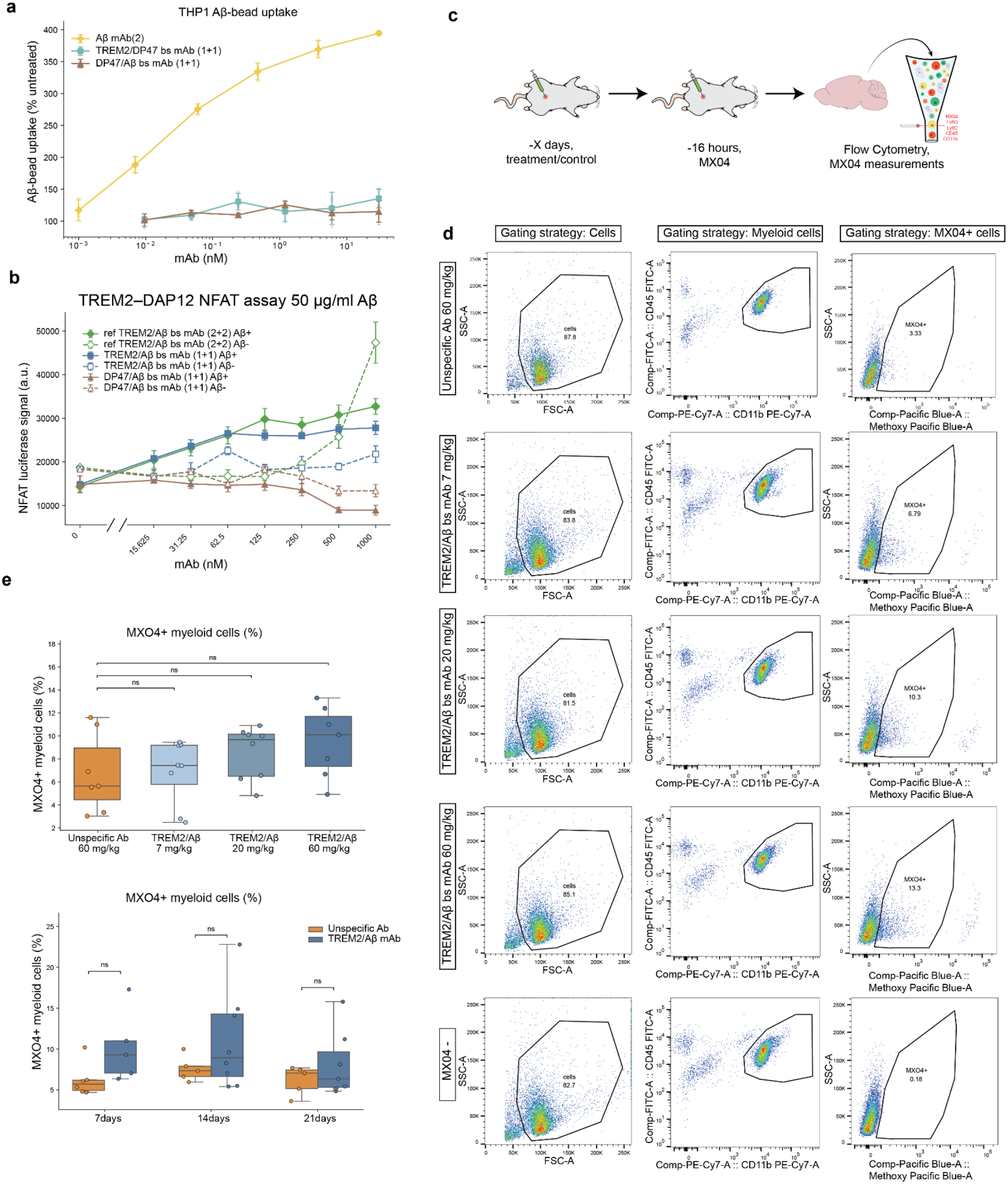
Functional characterization of the TREM2/Aβ bispecific antibody in vitro and in vivo. **(a)** THP-1 uptake of Aβ-coated pHrodo beads, normalized to untreated cells, following treatment with the indicated antibodies. Points denote technical replicates; symbols show mean ± s.d. **(b)** TREM2–DAP12 NFAT luciferase reporter activity for the indicated antibodies with or without 50 µg/ml immobilized Aβ. Data are mean ± s.d. from three technical replicates. **(c)** Timeline for MX04 labelling and flow cytometry based quantification of myeloid-cell MX04 uptake. **(d)** Representative flow cytometry plots showing the sequential flow cytometry gating strategy used to identify the target cell populations. Total cells were first gated based on forward scatter (FSC) and side scatter (SSC) properties to exclude debris, followed by the specific selection of the parent myeloid cell population (CD45+CD11b+). The plots on the right demonstrate the identification of MXO4+ myeloid cells across the different treatment conditions (unspecific antibody, TREM2/Aβ bispecific antibody at 7, 20 or 60 mg/kg). To ensure the accurate quantification of specific amyloid phagocytosis, the final analytical gate was conservatively drawn to exclude a hyper-fluorescent subpopulation (MX04^high^) indicative of non-specific dye accumulation in structurally compromised cells. For each treatment group, one representative mouse is shown. A negative control sample from a mouse not injected with MXO4 was used to define the background fluorescence and set the threshold for MXO4 positivity. **(e)** Top, percentage of MXO4+ brain myeloid cells across dose groups (control, n = 7; TREM2/Aβ, 7/20/60 mg/kg, n = 8/8/7). Statistics used log2-transformed values in a linear model with experimenter and experimental day as covariates, followed by Dunnett’s test versus control. Bottom, percentage of MXO4+ brain myeloid cells at 7, 14 and 21 days after TREM2/Aβ or control antibody (60 mg/k); n = 6/5, 5/8 and 5/7 control/treatment mice, respectively. Groups were compared by two-sided Wilcoxon rank-sum tests with Holm correction. ns, not significant.

**Extended Data Fig. 2:**
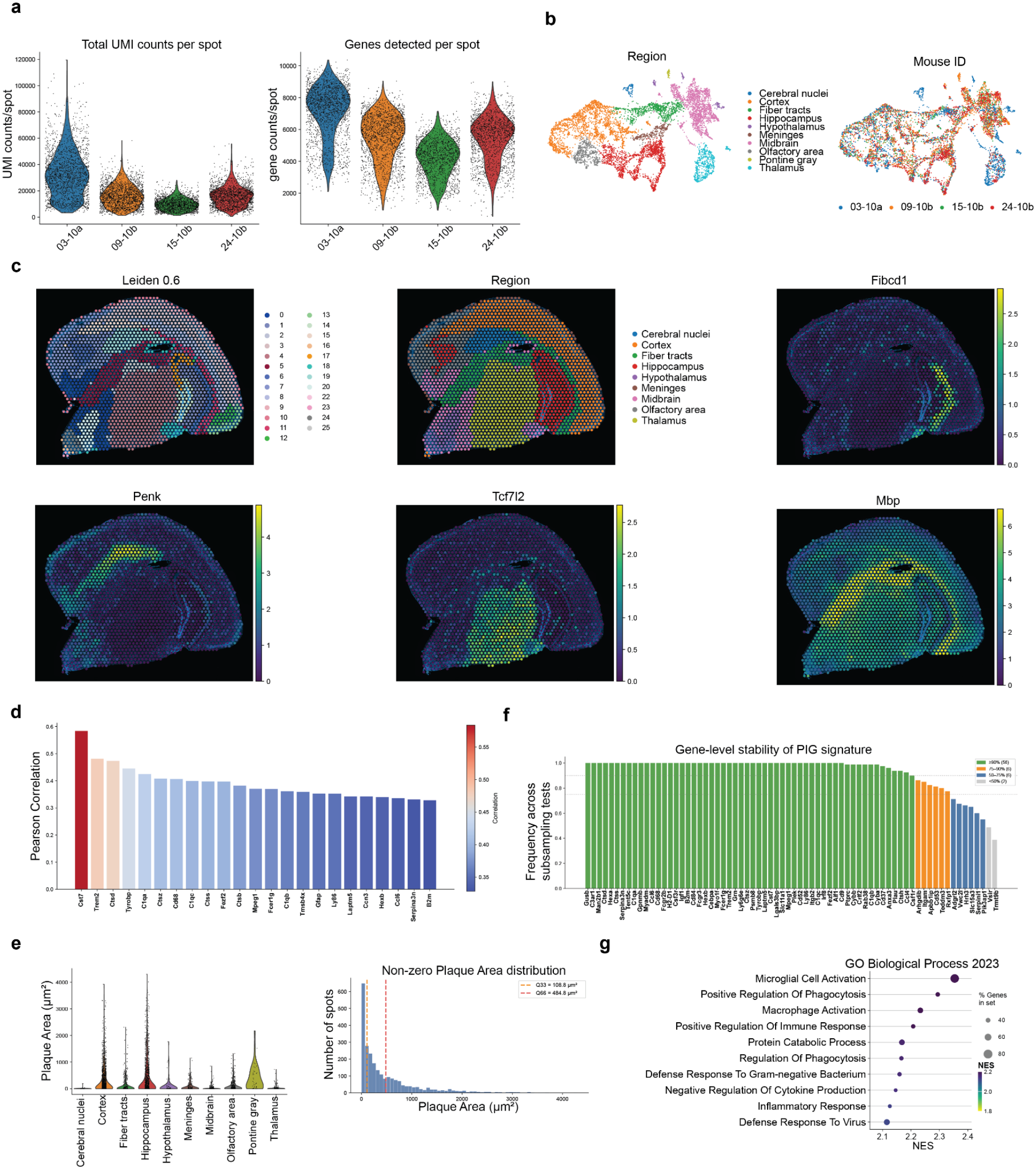
Quality control, anatomical annotation, plaque burden and PIG signature robustness. **(a)** Total UMI counts and genes detected per Visium spot after quality-control filtering (*n* = 4 mice; 7,303 spots). Sample-adaptive UMI thresholds were 1,000–120,000 for V42L21-291_A1 and 500–60,000 for the remaining samples. **(b)** UMAP embeddings of all 7,303 spots coloured by anatomical region (top) and mouse (bottom), based on Harmony-corrected principal components. **(c)** Spatial maps of 26 Leiden clusters, consolidated anatomical annotations and representative regional markers (*Fibcd1*, *Penk*, *Tcf7l2* and *Mbp*) in sample 03-10a. **(d)** Pearson correlations between per-spot log-normalized gene expression and immunofluorescence-derived plaque area for genes with *r* ≥ 0.3. Highest correlations included *Cst7* (*r* = 0.58), *Trem2* (0.48), *Ctsd* (0.47), *Tyrobp* (0.45) and *C1qa* (0.43). **(e)** Plaque burden across anatomical regions (top) and distribution of non-zero plaque area within cortex, hippocampus, thalamus and fiber tracts (bottom; 2,487 plaque-positive of 4,634 spots). Dashed lines indicate tertile thresholds among plaque-positive spots (108.8 and 484.8 µm²), defining low, medium and high plaque burden. **(f)** Robustness filtering of plaque-induced genes by spot subsampling. DESeq2 was repeated across 80 subsampled datasets spanning 5–20% spot dropout. Bar height indicates the frequency with which each gene appeared among the top 70 plaque-associated genes; 56 genes retained in ≥90% of iterations defined the final PIG signature. **(g)** Top 10 individual GO Biological Process terms from preranked GSEA using DESeq2 Wald statistics. Dot size indicates leading-edge gene fraction and colour indicates FDR.

**Extended Data Figure 3.**
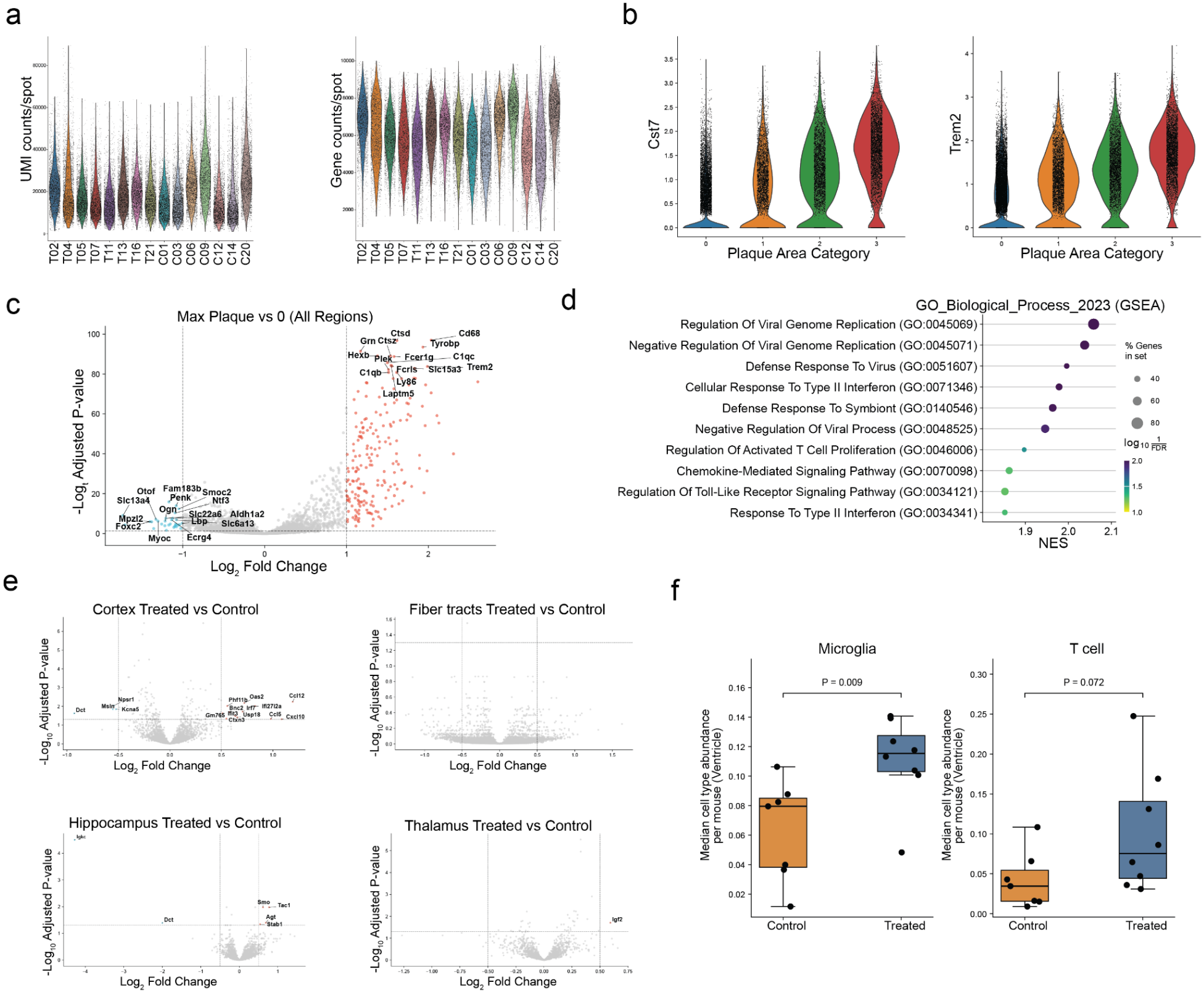
Spatial transcriptomic characterization of treatment effects in plaque-affected brain regions. **(a)** Total UMI counts and genes detected per Visium spot after quality-control filtering across 15 mice. The upper UMI threshold was 65,584 and was increased to 90,000 for three high-count samples; spots with <1,000 UMIs or at tissue edges were excluded. **(b)** *Cst7* and *Trem2* expression across plaque-burden categories in plaque-affected regions. Category 0 denotes plaque-free spots; categories 1–3 correspond to tertiles among plaque-positive spots (85.7 and 356.2 µm² thresholds). **(c)** Volcano plot of plaque-associated differential expression across plaque-affected regions. Pseudobulk counts were analysed with DESeq2 using mean plaque area as a continuous covariate while accounting for region and treatment condition. Effects were evaluated at the maximum observed mean plaque area relative to zero plaque area. Of 8,418 genes tested, 1,824 were significant (adjusted *P* < 0.05). Thresholds and colours are as in Fig. 3d. **(d)** Top enriched GO Biological Process terms from preranked GSEA of the all-region treated-versus-control contrast. Genes were ranked by DESeq2 Wald statistic; dot size indicates gene-set size and colour indicates FDR. Terms shown have FDR < 0.25. **(e)** Per-region volcano plots of treatment-associated differential expression in cortex, thalamus, hippocampus, olfactory area and fiber tracts. DESeq2 models included mean plaque area and treatment condition. Thresholds and colours are as in Fig. 3d. **(f)** Cell2location-estimated microglial and T-cell abundance in ventricle-annotated spots. Each point represents the median abundance across spots for one mouse (*n* = 8 treated, *n* = 7 control). Boxplots show median, interquartile range (IQR) and 1.5 × IQR whiskers. *P* values shown are nominal two-sided Mann–Whitney tests; neither comparison was significant after multiple-testing correction.

**Extended Data Figure 4.**
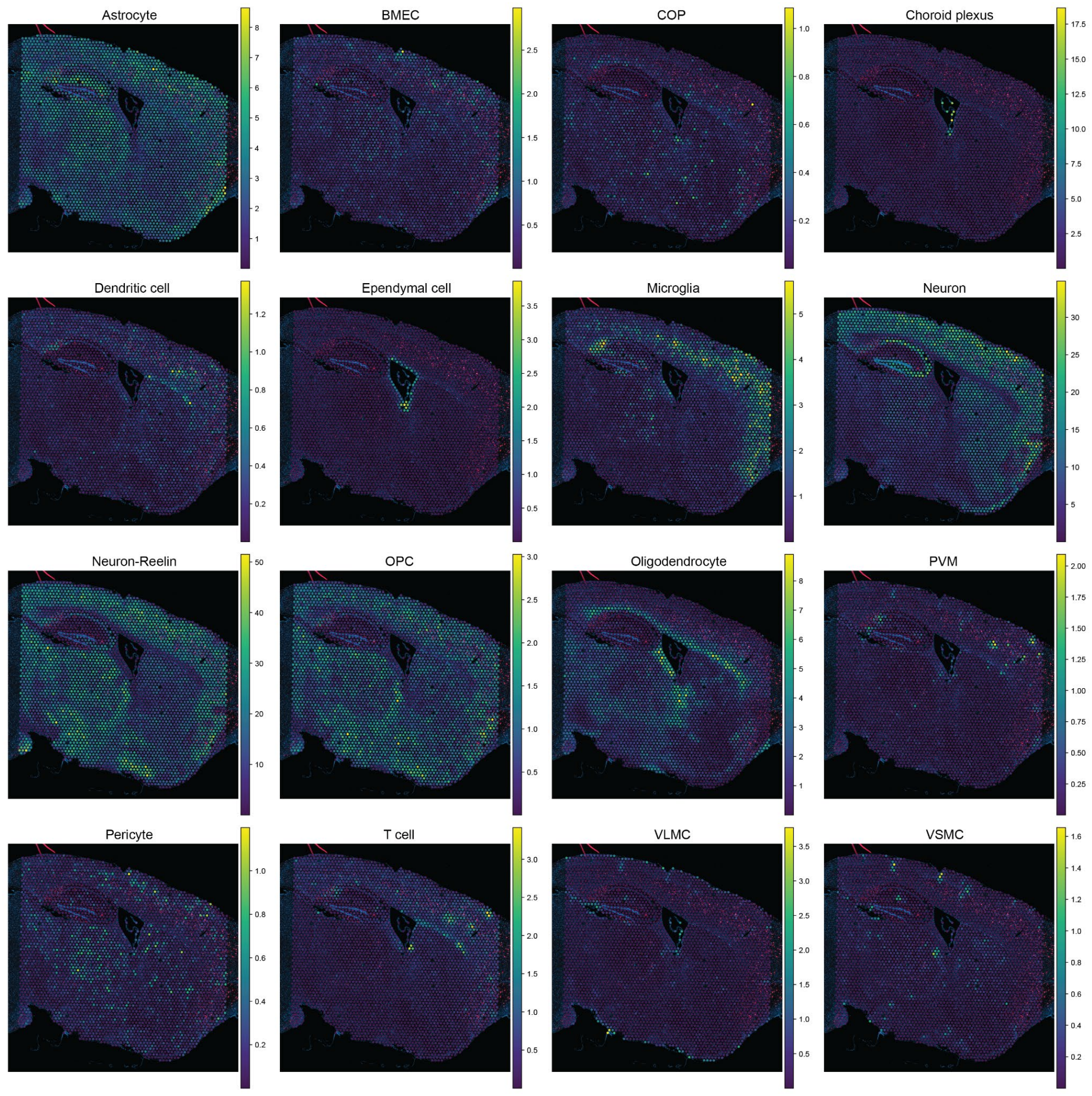
Spatial distribution of deconvolved cell-type abundances across the brain. Spatial maps of cell2location-estimated abundances for 16 cell types in representative treated sample T13 (mouse M13). Colour intensity indicates the posterior 5th-percentile (q05) abundance estimate per Visium spot. Cell types shown are astrocytes, brain microvascular endothelial cells (BMECs), committed oligodendrocyte progenitors (COPs), choroid plexus cells, dendritic cells, ependymal cells, microglia, neurons, Reelin⁺ neurons, oligodendrocyte precursor cells (OPCs), oligodendrocytes, perivascular macrophages (PVMs), pericytes, T cells, vascular and leptomeningeal cells (VLMCs) and vascular smooth muscle cells (VSMCs).

**Extended Data Figure 5.**
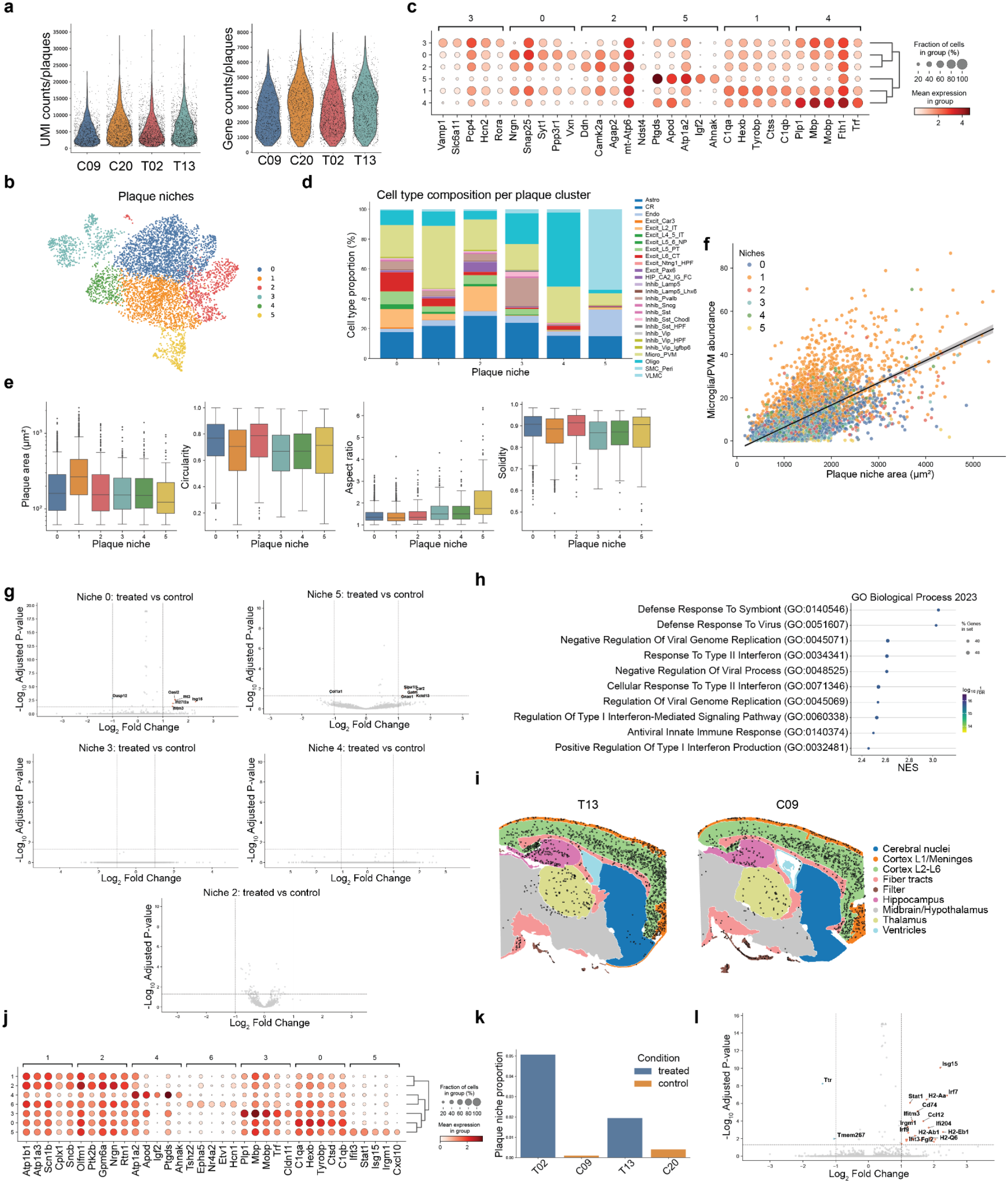
Plaque-niche clustering, cellular composition and treatment-associated transcriptional changes in Visium HD data. **(a)** Total UMI counts and numbers of detected genes across individual plaque niches, grouped by sample, before normalization. **(b)** UMAP embedding of 5,660 plaque niches coloured by Leiden-defined niche identity. **(c)** Top five differentially expressed genes per plaque niche, ranked by Wilcoxon test statistic (z-score). Dot size indicates the fraction of expressing niches and colour mean expression. **(d)** Estimated cell-type composition across plaque niches from cell2location. **(e)** Box plots showing plaque area (µm², logarithmic scale), circularity, aspect ratio and solidity across plaque niches, calculated from the unexpanded plaque segmentation. Small plaques were excluded, for which shape measurements are unreliable. Boxes indicate the median and IQR; whiskers extend to the most extreme values within 1.5 × IQR. **(f)** Relationship between estimated microglia/perivascular macrophage (PVM) abundance and plaque area (µm²), coloured by niche identity; black line indicates a linear regression fit. **(g)** Pseudobulk differential expression between treated and control samples in niches 0, 2, 3, 4 and 5 (*n* = 2 mice per group). Genes with Benjamini–Hochberg-adjusted *P* < 0.05 and |log₂ fold change| > 1 are highlighted as upregulated (red) or downregulated (blue). **(h)** Individual GO Biological Process terms with FDR < 0.25 from gene set enrichment analysis of treated-versus-control niche 1 Wald statistics. Dot position indicates normalized enrichment score (NES), dot size gene-set size and colour FDR q-value. **(i)** BANKSY-derived brain-region annotations in representative treated (T13) and control (C09) samples, with plaque boundaries overlaid in black. **(j)** Top five differentially expressed genes per plaque niche after Harmony correction for regional effects, ranked by Wilcoxon test statistic (z-score); visual encoding as in **c**. **(k)** Proportion of the interferon-responsive Harmony-defined plaque niche (niche 5) in each sample, grouped by treatment condition. **(l)** Pseudobulk differential expression between treated and control samples within niche 0 defined after Harmony correction for regional effects (*n* = 2 mice per group).

**Extended Data Figure 6.**
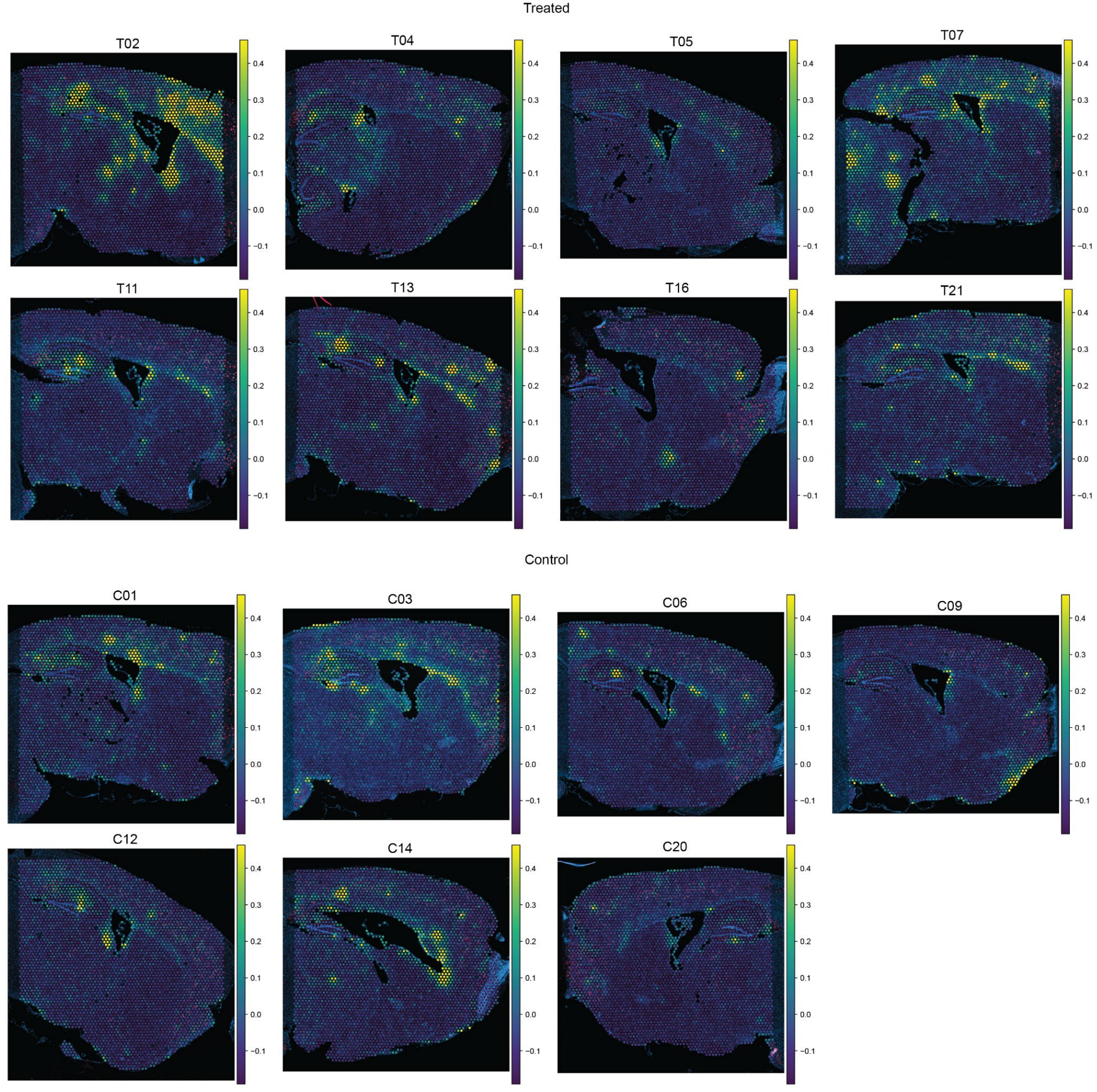
Spatial distribution of the Visium HD-derived TREM2/Aβ bispecific antibody-response signature across the Visium cohort. Spatial maps of the Visium HD-derived TREM2/Aβ bispecific antibody-response signature across all 15 Visium samples, grouped by treatment condition (TREM2/Aβ bispecific antibody, top; DP47-PGLALA control, bottom). The signature comprised genes upregulated in the Visium HD treated-versus-control comparison (adjusted *P* < 0.05, log₂ fold change > 1) and was scored per spot using Scanpy score_genes. Colour intensity indicates signature score on a shared scale clipped to the 1st–99th percentile range.

**Extended Data Figure 7.**
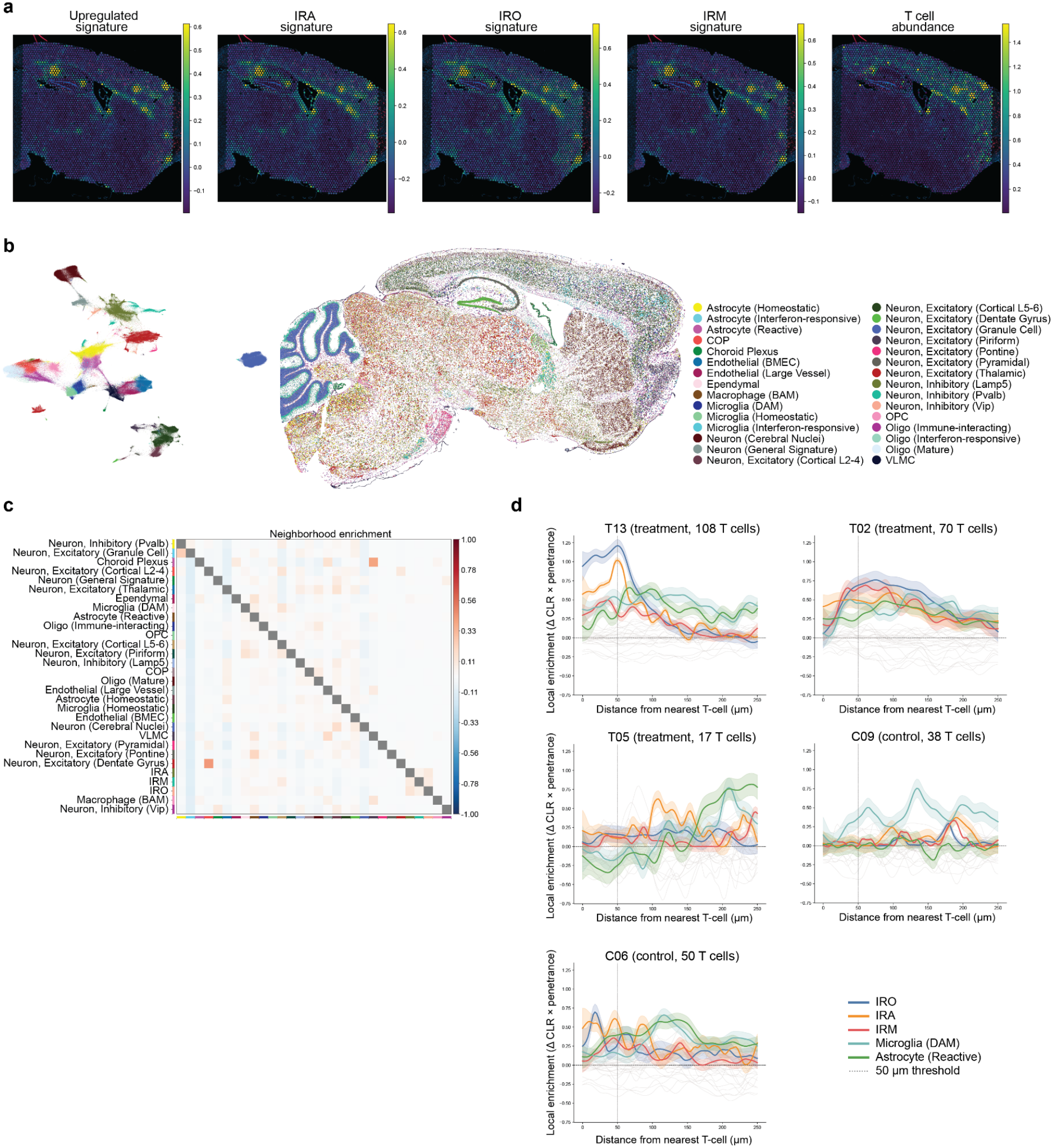
Spatial organization of treatment-associated signatures and Xenium-defined cell types. **(a)** Spatial maps of gene signature scores and predicted T-cell abundance in a treated Visium sample (T13). From left to right: Visium HD-derived treatment-response signature, interferon-responsive astrocyte (IRA), oligodendrocyte (IRO) and microglial (IRM) signature scores, and cell2location-predicted T-cell abundance. Gene signature scores were calculated using Scanpy score_genes, and T-cell abundance represents the posterior 5th-percentile (q05) estimate from cell2location. Colour scales were clipped at the 1st and 99th percentiles. **(b)** UMAP embedding of Xenium cells across five samples and spatial map of a representative treated sample (T02), both coloured using the same granular cell-type annotation. Mixed-identity populations were excluded, yielding 30 annotated cell types. **(c)** Spatial neighborhood enrichment across all Xenium samples, determined using CellCharter. Colour indicates neighborhood enrichment z-score (red, spatial co-localisation; blue, spatial avoidance). Only inter-cell-type enrichment is shown; self-enrichment along the diagonal is omitted. **(d)** Distance-resolved enrichment around CD3⁺ T cells for all five animals (T13, T02, T05, C06 and C09), calculated as in Fig. 5h. The five cell types with the highest mean enrichment in Fig. 5i are highlighted consistently across animals. Lines indicate fitted enrichment profiles, shading shows 95% predictive intervals and dotted lines mark the 50-µm threshold.

